# Predicting the structure of proteins on the ribosome with RiBoltz2

**DOI:** 10.64898/2026.12.05.771587

**Authors:** Jonathan R. Ouyang, Rachel Green, Allen R. Buskirk

**Affiliations:** Department of Molecular Biology & Genetics, Johns Hopkins University School of Medicine, Baltimore, MD 21204; Howard Hughes Medical Institute, Johns Hopkins University School of Medicine, Baltimore, MD 21204

## Abstract

The ribosome binds hundreds of proteins that regulate its function, yet the structural basis of many of these interactions remains inaccessible. Some ribosome-associated proteins are intrinsically disordered and many bind to the ribosome only transiently, frustrating both experimental imaging and computational prediction. The sheer size of the ribosome further complicates efforts to predict structures. Here we present RiBoltz2, a pipeline built on the Boltz-2 architecture that predicts the structures of proteins bound to the ribosome in under five minutes on a single Nvidia A100 GPU. RiBoltz2 simplifies the prediction task by folding a protein against a scaffold carved from a reference ribosome structure, rather than a complete ribosome. We predict structures of ribosome complexes containing several previously intractable proteins: the E3 ubiquitin ligase Hel2, the endonuclease Cue2, and the enigmatic eIF2A. These predictions reveal potential structural explanations for Hel2 collision sensing, the two functional modes of Cue2, and suggest a role for eIF2A as a 40S hibernation factor. Furthermore, we identify previously unknown ribosome binding proteins in *E. coli* and experimentally verify that YigA, one of the hits from the screen, associates with ribosomes on sucrose gradients. RiBoltz2 can be generalized to other megadalton-scale complexes, including those responsible for chromatin remodeling, transcription, splicing, and proteolysis.

## Introduction

Artificial intelligence tools such as AlphaFold that predict the 3D structure of most rigid proteins with high accuracy have been transformative for biologists [1–3]. Modern versions of AlphaFold-like models are capable of predicting heterologous complexes of DNA, RNA, and protein and even have some ability to model small molecules and lipids [3–5], greatly expanding the accessible set of predicted structures. AlphaFold modeling has been used for many applications *in silico*, including generating structural hypotheses [6–8], refining and augmenting experimental structural data [9–12], and discovering protein-protein interactions [13–16].

Despite this impressive progress, working with large macromolecular complexes such as the ribosome has been beyond the scope of AlphaFold-like models due to limits in computational power. This limitation is frustrating for those of us who study protein synthesis, since in addition to the approximately 80 core proteins and 3 or 4 rRNAs that make up the eukaryotic ribosome itself [17], hundreds of other proteins bind to and regulate the ribosome [18,19]. Some of them are required for normal ribosome function, including initiation, elongation, termination, and recycling. Others bind near the peptide exit tunnel to regulate protein folding, add post-translational modifications, and target the protein to the correct location in the cell [20]. Additionally, when problems arise during protein synthesis, ribosome-associated proteins function as sensors of ribosome stalling and collisions, rescuing the ribosomes, targeting the nascent polypeptide for degradation, and signaling to the cell more generally to induce cell cycle arrest or apoptosis [21–23]. Determining the 3D structure of these interactions between proteins and ribosomes is a crucial step to understanding their mechanism and function.

However, existing computational methods fall short for several reasons. First, while recent models are increasingly capable of predicting complexes of multiple proteins [3,5], it is prohibitively difficult to model a complex as large as the ribosome [24]. Although recent advances have allowed prediction of large macromolecular complexes using specialized setups with large numbers of GPUs (e.g. 64 Nvidia B300 GPUs totaling ∼18.4 TB VRAM) [24], these levels of resources are currently out of reach for most scientists. Second, although physics-based rigid-body docking is commonly used to assign density from experimental structure determination, this technique only works if there is already a known structure of the protein of interest [25]. Finally, some proteins are intrinsically disordered in solution, and only form structures when interacting with the ribosome, such that AlphaFold and other state-of-the-art models struggle to predict their structure with confidence [26]. Thus, existing computational methods are mostly unable to reliably, efficiently, and accurately predict structures of proteins on the ribosome.

Experimental techniques often encounter problems as well: imaging proteins with intrinsically disordered regions on the ribosome with electron microscopy sometimes only captures a few ordered interactions (e.g. a few motifs of ZAKα on the human ribosome) [27–29]. Often, because proteins bind only transiently, structures are elusive, even with cryo-electron microscopy, as the protein dissociates from the ribosome during sample preparation or is too flexible to provide reliable electron density (this likely explains the difficulties with Hel2/ZNF598) [22,30]. Thus, despite progress in cryo-EM methods, obtaining structures of proteins bound to the ribosome remains challenging.

Here we present RiBoltz2, a multi-model pipeline built on the Boltz-2 architecture [5], which reliably and quickly predicts the structure of proteins bound to the ribosome. RiBoltz2 is capable of rapid inference (< 5 min) on a single Nvidia A100 GPU by simplifying the prediction task, folding a protein against a scaffold carved from a reference ribosome structure. Using RiBoltz2, we produce the first predicted structures of several eukaryotic translation factors in complex with the ribosome: the E3 ubiquitin ligase Hel2 and the endonuclease Cue2 from *S. cerevisiae*, and eIF2A from humans. Based on these structures, we propose models for the basis of Hel2 binding and specificity as a collision sensor, the basis for the two functional modes of Cue2, and a role for eIF2A as a 40S hibernation factor. Furthermore, we devise an *in silico* screening procedure to identify ribosome binding proteins from among the uncharacterized soluble proteins in *E. coli*. This screen successfully recovers several candidates with plausible roles in protein synthesis. We experimentally validate the top hit, the conserved protein YigA, as a ribosome-binding protein. We make publicly available several implementations of RiBoltz2 on GitHub, in Google Colab, and as a simple package for local use, and we also make available the benchmark dataset and all confidence and screening models.

## Results

### RiBoltz2 architecture

Boltz-2 is an open-source reproduction of AlphaFold3 optimized for speed and memory [5]. At the time of its release, Boltz-2 was the most efficient macromolecular structure prediction model maintaining state-of-the-art accuracy. However, Boltz-2, like most transformer-based models, suffers from cubic memory scaling due to its triangular attention mechanism. Although Boltz-2 contains optimizations that increase memory efficiency, its cubic scaling means that a single-GPU prediction is limited to about 2,000 tokens (where one token represents one nucleotide or one amino acid) or approximately 18,000 atoms. This makes prediction prohibitively difficult for most large complexes, including the *S. cerevisiae* ribosome, a 3.3 MDa complex containing more than 5,400 nucleotides and 12,000 amino acids (roughly 370,000 atoms including hydrogens).

Our approach builds on the fact that most of the ribosomal structure is not needed to predict binding of a protein to a single site on the ribosome. A common method of saving memory in structural predictions is to truncate the input sequence at an arbitrary value. Instead, we “carve” out relevant sequences in three-dimensional space using a reference structure (Fig. 1a), preserving the interface between the ribosome and its ligand. Our approach is like using a melon baller on the ribosome: RiBoltz2 takes in a reference structure of interest and carves out “scaffolds” using experimental data (e.g. crosslinking), or simply guesswork (e.g. in a high-throughput screen). The entire surface of the ribosome across both subunits is tiled by roughly thirty scaffolds.

**Figure 1.**
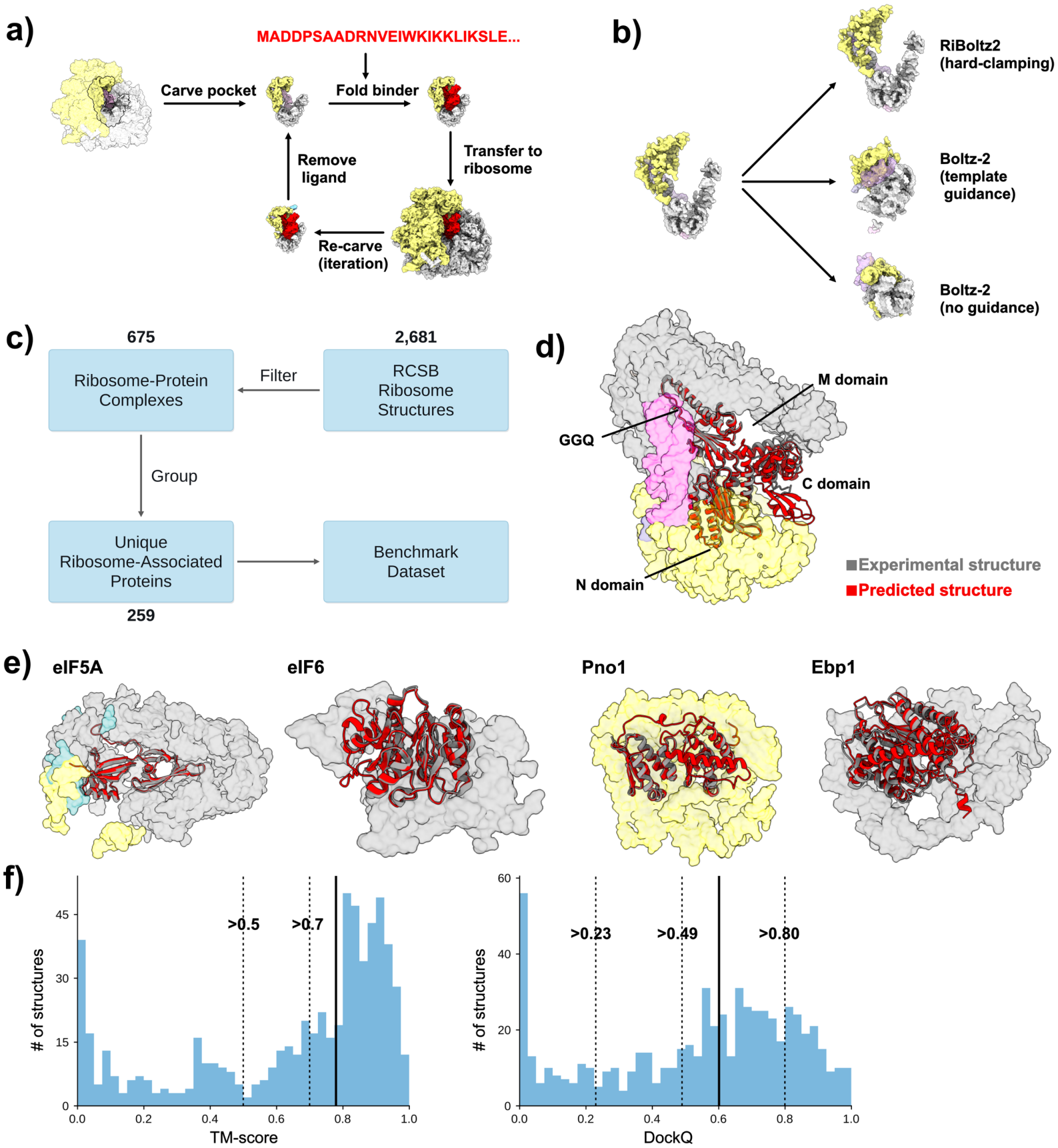
Overview of the RiBoltz2 pipeline and benchmarking. a) Schematic of the RiBoltz2 pipeline, including carving, folding of the ligand against the scaffold, and iteration (PDB_ID: 6XA1). b) Comparison of three strategies to maintain the structure of the scaffold during inference: our hard-clamping process, the native Boltz-2 template guidance, and no restraints. c) Construction of the ribosome/protein complex benchmark from the PDB. d) Structural alignment of eRF1 predicted in the carved pocket (red) against experimental structure (gray), using the ribosome context for superimposition (PDB_ID: 6XA1). e) Similarly overlaid predicted (red) and experimental (gray) structures for eIF5A (PDB_ID: 8BN3), eIF6 (PDB_ID: 7ZS5), Pno1 (PDB_ID: 7WTO), and Ebp1 (PDB_ID: 6SWA). f) Distribution of DockQ and TM-score metrics for the benchmark and associated quality cutoffs (dotted lines). The median is shown in a solid black line.

The scaffolds are centered around one or more ribosomal proteins (r-proteins), which we define as the “anchor.” We select the rRNA nucleotides and r-protein residues surrounding the anchor protein within a given radius (<=20 Å) and truncate the primary sequences accordingly. During structure prediction, we force these sequence fragments to continuously conform to the reference structure and allow the target protein to fold against the scaffold, but only in the regions that were originally surface exposed. After predicting a target protein binding to a scaffold, we often refine the prediction with more cycles (“iteration”) by carving out a revised scaffold, in case part of the binding site was lost in the initial scaffold definition (Fig. 1a).

Maintaining the structure of the scaffold as it originally appears in the reference structure is a key requirement for RiBoltz2. In particular, the challenge comes from the need to enforce arbitrary conformations even in cases where the resulting truncated structure would not be thermodynamically stable on its own. Although a native form of template steering exists for Boltz-2, it is unable to maintain the scaffold conformation as it is subject to physical constraints learned during training (Fig. 1b). Instead, our approach is to directly modify the diffusion of Boltz-2 to enforce the original conformation of the scaffold, allowing us to bypass these physical constraints. Note that this means that we can no longer rely on the confidence metrics inherent to Boltz-2, requiring us to develop our own metric to score predictions, as described below.

### Model validation with known structures

To our knowledge, no benchmark currently exists for the task of ribosomal complex prediction and megadalton complex prediction more generally. We note that the original Boltz-2 model was explicitly not trained on large structures, including ribosomal complexes: anything over 5,000 residues was excluded [5]. Therefore, to construct a benchmark for RiBoltz2, we processed 2,681 ribosome-containing structures from all three domains of life in the RCSB, removing structures which contained more than one non-ribosomal chain, resulting in a set of 675 structures representing 259 unique ribosome-associated proteins (Fig. 1c). Without additional rounds of training, we used RiBoltz2 to predict the structures of these 259 proteins on scaffolds carved from their PDB structures. We then compared our predicted structures of each target protein against the experimental structure.

For example, we predicted the structure of the release factor eRF1 bound to a complex scaffold carved from the human 80S ribosome (Fig. 1a), including rRNA and r-protein fragments from both the small (yellow) and large (grey) subunits, peptidyl-tRNA in the ribosomal P site (pink), and mRNA with a stop codon in the decoding center of the A site. The predicted structure of eRF1 is shown in red together with the experimentally derived structure in grey (PDB_ID: 6XA1, [31]) in Fig. 1d. The two eRF1 structures are largely overlapping, in both the N domain that binds the small subunit (decoding the stop codon) and the M domain whose GGQ motif is positioned near the peptidyl-transferase center in the large subunit where it catalyzes hydrolysis of the peptide from the P-site tRNA. The models differ in the positioning of the C domain at the surface of the ribosome, perhaps because part of this domain (residues 332 -372 and 422 -437) was not resolved in the cryo-EM structure [31]. Overall, the two structures are highly similar, with a template modeling score (TM-score) of 0.88. This result highlights the ability of RiBoltz2 to correctly fold and dock proteins on scaffolds carved from the ribosome. While free eRF1 structures were likely in the original Boltz-2 training set, the structures of eRF1 on the ribosome and indeed any ribosome structures in the PDB were excluded during training [5], meaning that RiBoltz2’s success in this case arises from its prediction rather than rote memorization of the structure of the complex.

RiBoltz2 accurately predicts the structures of several factors bound to other sites of the ribosome as well. For example, the elongation factor eIF5A in *S. cerevisiae* binds in the ribosomal E site close to the L1 stalk and promotes peptide-bond formation when ribosomes stall [32,33]. RiBoltz2 correctly positions eIF5A on a scaffold primarily comprised of 25S rRNA and uL1 (Fig. 1e, red) with a TM-score of 0.94. An exposed loop in the N-terminal domain reaches toward the peptidyl-transferase center, as shown experimentally (grey, PDB_ID: 8BN3) [34]. Similarly, the predicted structure of yeast eIF6 (Tif6) nicely overlays the experimental structure (TM-score 0.97) on a scaffold carved from the 60S subunit containing 25S rRNA, uL14, and eL24 (Fig. 1e, PDB_ID: 7ZS5) [35]. eIF6 binding to 60S subunits blocks subunit joining, and this factor plays an important role in 60S assembly and quality control [36]. Likewise, RiBoltz2 accurately predicts the binding of the yeast 40S assembly factor Pno1 to the platform region of a pre-40S intermediate (TM-score 0.98), using a scaffold containing rRNA and uS11 (Fig. 1e, PDB_ID: 7WTO) [37]. Note that residues 1-92 are not modeled in the cryo-EM structure but are predicted to form an N-terminal helix (Fig. 1e). Pno1 stays associated with pre-40S intermediates in the cytoplasm until eS26 is incorporated, an important quality control step [36]. Finally, we predicted binding of the mouse Ebp1 protein to the back of the mature 60S subunit where nascent peptides leave the exit tunnel. Using a scaffold consisting of rRNA, uL23, uL24, and eL19, RiBoltz2 accurately captures the binding pose of this factor (Fig. 1e, TM-score 0.90, PDB_ID: 6SWA) whose function is poorly understood. Although Ebp1 is homologous to the yeast biogenesis factor Arx1 [38,39], it may play a broader role in mice, regulating the binding of other critical factors that interact co-translationally with the nascent polypeptide chain [40]. These vignettes show some examples of how well RiBoltz2 predicts the binding of factors across a wide variety of sites on the ribosome.

Because our method simultaneously combines whole-chain de novo folding as well as docking, we report a wide variety of metrics (Fig. 1f, Fig. S1). Across the 259 predicted proteins, we achieved a median TM-score of 0.75, where 0.7 is the threshold typically used to report a near-experimental quality pose [41,42]. Similarly, we report a 56% stringent success rate (TM-score >= 0.7) and a 68% general success rate (TM-score >= 0.5). Evaluating the ribosome-protein interface in the predicted structures, we observe a median whole-protein RMSD of 3.7 Å, a median interface-RMSD of 2.3 Å, and a median Fnat score (fraction of native contacts) of 0.65 (Fig. S1). These three metrics are included in calculating the DockQ score, which is the most widely used metric [43,44]. The median DockQ score for our predictions in the benchmark is 0.60 (Fig. 1f). Using the typical quality score cutoff of DockQ > 0.23, 77% of our predictions are successful [43,44]. Therefore, RiBoltz2 achieves competitive and practical accuracy on an absolute scale against models that predict protein structure and those that dock proteins to a target, despite the more difficult task of simultaneously doing both. This establishes its usefulness for docking known ribosome binding proteins to known sites, predicting the details of the interactions at the interface.

### Scoring predicted structures

Although in many cases RiBoltz2 accurately predicts the structures of proteins on the ribosome (where we can compare predictions with experimental structures), it sometimes falls short: 32% of predictions in the benchmark have TM-scores < 0.5 (Fig. 1f). In predicting structures of complexes that have not yet been solved experimentally, it would be helpful to have a metric for how reliable a given prediction is. The problem is that the usual metrics in Boltz-2, including the confidence score based on both ipTM and pLDDT, cannot be trusted in RiBoltz2; these metrics are compromised by forcing scaffolds to maintain the same conformations that they originally had in their native ribosomal contexts.

We therefore developed two external models that score the confidence of structures predicted by RiBoltz2. We derived biophysical features of the interface (e.g. number of hydrogen bonds, ΔG per residue, shape complementarity, solvent accessible surface area, etc.) using PyRosetta [45] and then trained a Random Forest classifier that builds a decision tree based on these features (Fig. S2a). The classifier was trained on a dataset with 1207 protein-scaffold structures from the benchmarking experiments described above. The set of positives (n=472) comprises structures predicted correctly in the benchmark (TM-score > 0.4, Fig. 2a). A set of easy negatives (n=533) includes bona fide ribosome-binding proteins bound against the wrong scaffold from the ribosome. Finally, a set of hard negatives (n=202) is made up of structures of ribosome-binding proteins bound to the correct scaffold but with TM-score < 0.4 in the benchmark (Fig. 2a).

**Figure 2.**
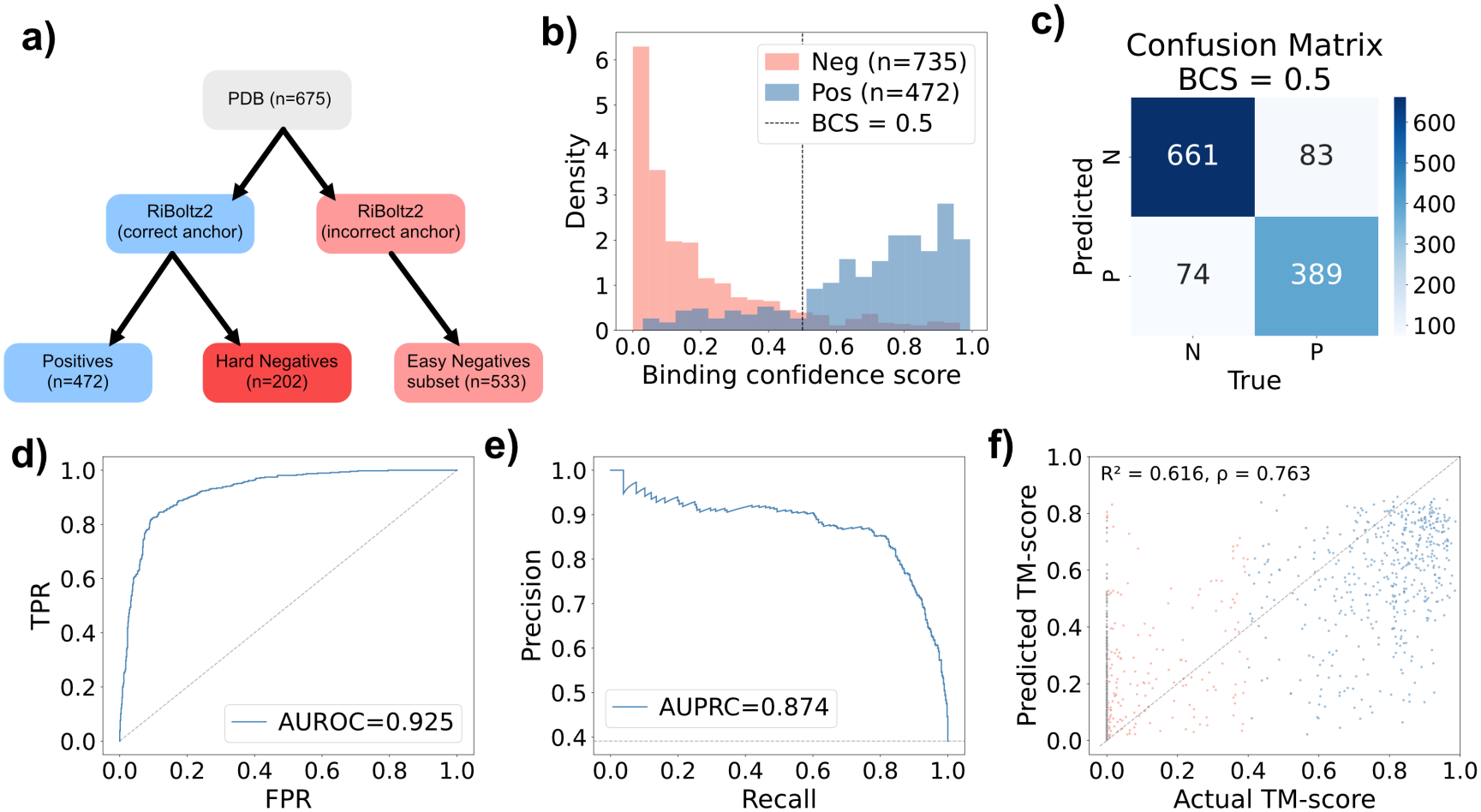
Training and testing of machine learning models yielding confidence metrics. a) Construction of the training set for a classifier and a regressor model that evaluate the predicted structures. b) Evaluation of the classifier model showing the score distributions for negatives and positives. c) Associated confusion matrix with the cutoff score of 0.5. d) Receiver-Operator curve for the classifier model. e) Precision-Recall curve for the classifier model. f) Scatterplot of the regression model predicted TM-score against actual TM-score.

We trained the classifier on this dataset, asking it to output a probability of binding between 0 and 1, which we call the binding-confidence score (BCS). The classifier performs well: a BCS score of 0.5 correctly identifies 389 of the 472 positives and 661 of the 735 negatives (Fig. 2b,c). The performance of the model across varying thresholds is described by the Area Under the Receiver-Operator Curve (AUROC), 0.925 (Fig. 2d), and Area Under the Precision-Recall Curve (AUPRC), 0.874 (Fig. 2e). Expanding the dataset by adding additional easy negatives does not increase model performance beyond this point (Fig. S2b).

We reasoned that a more informative model of the confidence in the prediction would also be useful. Therefore, in addition to training a binary classifier, we also trained a TM-score regression model on the same dataset, using the computed TM-score from the benchmarking experiments (Fig. 1f) or zero for the easy negatives. The regression model achieves good performance: the correlation between the estimated TM-score (which we call TM-R, for regression) and the actual TM-score is 0.76 (R^2^ = 0.62, Fig. 2f). Both the BCS and TM-R scores are well-calibrated to the ground truth of either binding probability or TM-score, respectively (Fig. S2c).

We acknowledge that these new metrics are not perfect nor are they as reliable as the ipTM or pLDDT scores commonly used in structural predictions. We emphasize the importance of refinement and replicability across seeds and iteration cycles; just as with any other structure prediction model, if multiple predictions converge on a single structure, it is more likely to be correct. Ultimately, the value of this tool is in generating testable structural hypotheses.

### Hibernation factor-like binding of eIF2A to the 40S

When eIF2A (not to be confused with eIF2α) was discovered in 1975, it was thought to be involved in canonical initiation by recruiting Met-tRNAi [46] until further analysis showed that role belonged to the eIF2 complex [47,48]. Several findings argue against a major role for eIF2A in initiation: knockouts are fully viable across model organisms [49–52] and do not show robust phenotypes even under stress conditions [53]. Although double knockouts with other initiation factors reveal modest phenotypes [49,50,54], the consensus is that eIF2A has little or no role in translation initiation [55]. One recent model suggests eIF2A sequesters 40S subunits to inhibit translation and alters the rate of 40S subunit turnover under stress [56,57]; these studies suggested that eIF2A interacts with r-proteins uS3 and uS2 [57]. We used RiBoltz2 to ask how 40S subunits bind to eIF2A, a protein whose function has been elusive for many years.

To predict structures of eIF2A bound to the 40S, we chose an initial binding pocket from the empty human 40S structure (PDB_ID: 7R4X, [58]) anchored on uS3 [57]. After two iterations, fine-tuning the scaffold, we find that predicted structures are highly consistent with a BCS score of 0.89 from the classifier and TM-R score of 0.76 from the regression model. The predicted structures show eIF2A occluding the mRNA entrance tunnel (Fig. 3a). The WD40 region of eIF2A and a small second helix (511-526) are predicted to bind uS3 and uS2, in agreement with previous experimental data [57], and contact neighboring chains such as eS10 (Fig. 3a,c). The lysine/arginine-rich unstructured C-terminal region (529-585) makes extensive contacts with the 18S rRNA, corroborating eCLIP data showing interactions between eIF2A and the 18S rRNA helices 21es6B and 21es6C at the entrance to the mRNA channel [59]. Strikingly, RiBoltz2 predicts that a helix-turn-helix domain (448-502) is threaded into the mRNA channel (‘mRNA-mimic’ Fig. 3b). Overlaying this structure with the 48S initiation complex reveals that binding of this helix is sterically incompatible with binding mRNA in the entrance tunnel (Fig. 3b), corroborating the model where eIF2A inhibits initiation. Additionally, the WD40 domain sterically occludes the binding site of eIF3G on uS3 (Fig. 3b, left), highlighting the incompatibility between eIF2A and the initiation complex.

**Figure 3.**
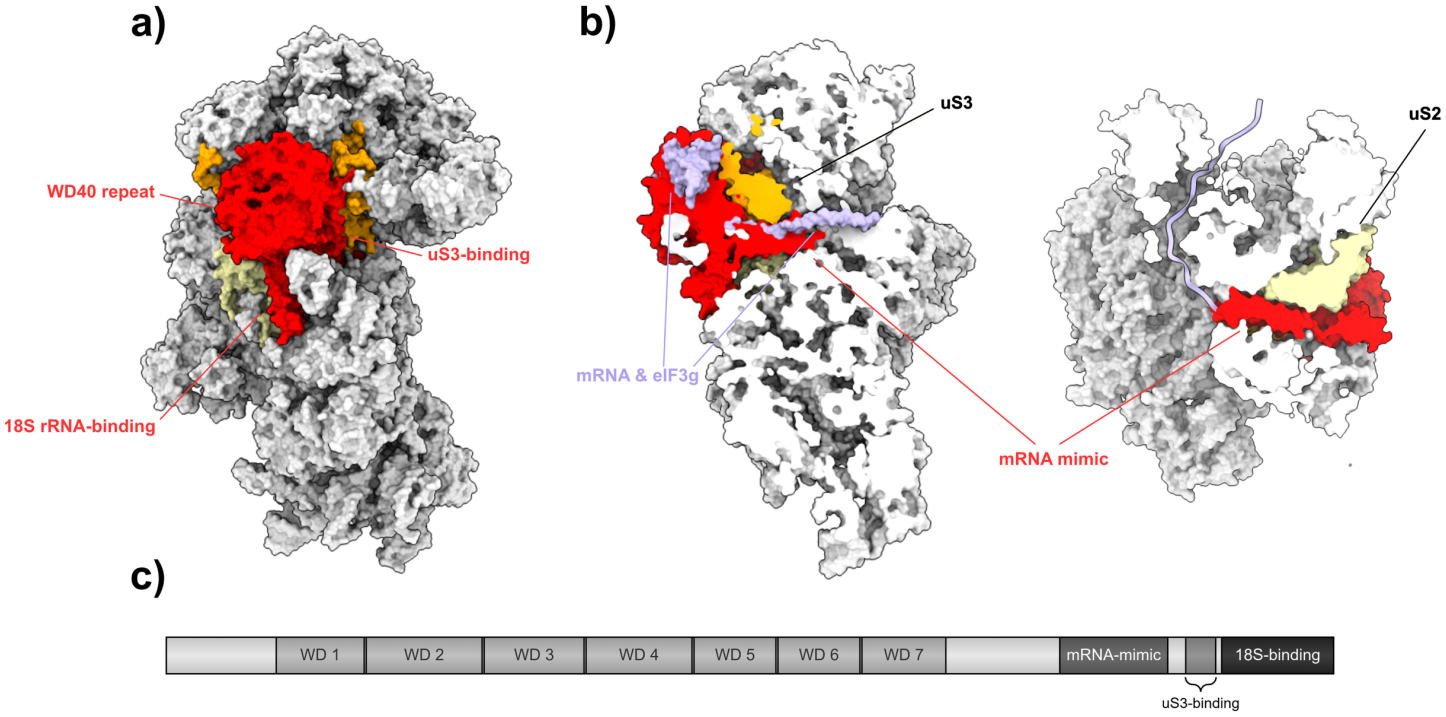
eIF2A binds the 40S in a hibernation factor-like structure. a) Structure of human eIF2A on the empty human 40S (PDB_ID: 7R4X). The WD40 domain of eIF2A binds uS3 and uS2, while the K/R-rich C-terminal motif binds inside the mRNA channel, and 18S-binding domains bind the 18S rRNA helix. b) Cutaway views of eIF2A, with the interface between uS3 (left) and uS2 (right) highlighted. Note how eIF2A is sterically incompatible with the mRNA in the channel as well as with eIF3g (left). c) Domain overview of eIF2A with newly identified domains marked.

Overall, these predictions suggest a model of eIF2A where the WD40 repeat domain binding to the 40S “caps” uS3, blocking recognition by the initiation complex, and the lysine-rich C-terminal region “corks” the entrance tunnel. This model is supported by data showing that adding high concentrations of eIF2A to an *in vitro* translation system strongly inhibits initiation, an effect reversed by adding additional 40S subunits [56,57]. Therefore, our data support a model of eIF2A as a 40S hibernation factor that upon binding, prevents initiation in a similar manner to existing ribosome hibernation factors, via insertion into the mRNA tunnel [60], reversibly sequestering 40S subunits in stress conditions or as a mechanism to regulate global translation.

### Conserved residues W122/F152 and ubiquitin coordinate the two functions of Cue2

Cue2 is a conserved endonuclease in the SMR-family that is recruited to collided ribosomes to cleave mRNA during No-Go Decay (NGD) [61,62]. A recent study of Cue2 activity revealed two NGD modes depending on whether the subunit splitter Slh1 is present, NGD^Slh1+^ and NGD^Slh1-^[62]. Both of these pathways require ubiquitylation of r-proteins by Hel2. When Slh1 is present (NGD^Slh1+^), Cue2 cleaves the mRNA between the first two collided ribosomes [62]; this NGD^Slh1+^ mode specifically depends on Cue2 residue W122, the UBA domain, and binding of Mbf1 to the collided ribosome at the interface [62]. In contrast, in the NGD^Slh1-^ mode, Cue2 cleaves upstream of the collided ribosomes, and this activity depends on the ability of its first two N-terminal CUE domains to recognize polyubiquitylation on eS7 [62]. Yet the structural characteristics of these two modes, how the modes are distinguished, and the role of various domains of Cue2 and the residue W122 are unknown.

To predict structures of Cue2 bound to the collided disome, we chose an initial binding pocket from the disome structure (PDB_ID: 6I7O, [63]) containing the r-proteins uS3 and eS7 since ubiquitylation of these proteins by Hel2 is a critical step upstream of Cue2 cleavage. Against this scaffold, we co-folded both Cue2 and Mbf1, a protein at the disome interface previously shown to be implicated in the NGD^Slh1+^ pathway [62]. Since Cue2 makes many contacts at the disome interface, we mapped out the binding pocket by iteration over three cycles, with or without ubiquitin chains coupled to eS7.

Cue2 is predicted to bind between the collided ribosomes, making contacts with both of the small subunits (Fig. 4a). This prediction is relatively confident, with a BCS score of 0.78 and TM-R score of 0.69. In this prediction, Cue2 interacts directly with both eS10 and Mbf1 (Fig. 4b); as a result, the N-terminal domain of Mbf1 is reoriented compared to the cryo-EM yeast disome structure without Cue2 [64] (Fig. 4c). Through these interactions, the SMR domain of Cue2 and its catalytic residues are positioned to cleave the mRNA at the disome interface (Fig. 4d). These observations could explain the requirement for Mbf1 for NGD^Slh1+^ mode: the binding and positioning of Cue2 at the disome interface may directly depend on the presence of Mbf1.

**Figure 4.**
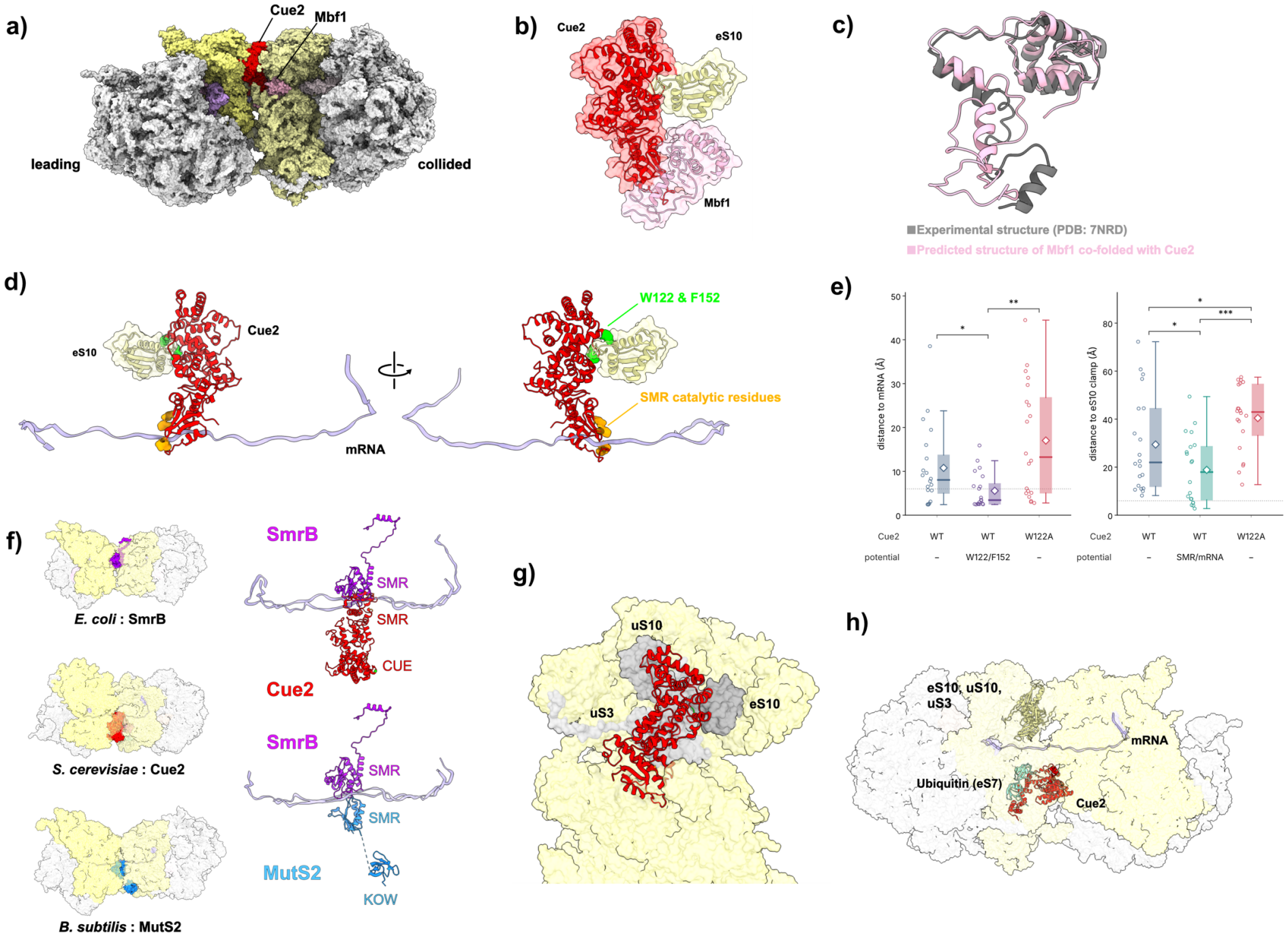
Two modes of action for Cue2. a) Predicted structure of Cue2 on the yeast disome (PDB_ID: 6I7O). b) Cue2 forms interactions with Mbf1 and eS10. c) Cue2’s SMR domain binds the unstructured N-terminus of Mbf1, inducing a conformation of Mbf1 not captured by existing structures. d) The SMR domain of Cue2 forms a catalytically competent structure, poised to cleave its mRNA substrate. Residues W122/F152 form a clamp surrounding eS10. e) The W122/F152 interaction helps position the SMR domain. Applying a potential to favor specific interactions shows that formation of the W122/F152 clamp results in significantly increased SMR orientation onto the mRNA and vice versa. Two-sided Welch’s t-test, log distance, Holm-corrected for three comparisons. *P < 0.05, **P < 0.01, ***P < 0.001. f) Comparison of the disome-binding SMR nucleases *E. coli* SmrB, *B. subtilis* MutS2, and the predicted structure of Cue2 on the corresponding disomes. Cue2 adopts a similar geometry to MutS2 and all three SMR domains bind the mRNA at the disome interface. g) Cue2 geometry is defined by CUE domains near canonically ubiquitylated r-proteins uS3, uS10, and eS10. h) In predictions with conditions instead mimicking NGD^Slh1-^, interaction of the CUE domains with ubiquitylated r-protein eS7 moves the SMR domain and W122/F152 away from their binding partners.

In this structure that we propose represents the NGD^Slh1+^ mode, we further find that Cue2 residues W122 and the conserved F152 bind r-protein eS10 in a clamping mechanism (Fig. 4d). *In silico* mutagenesis with the mutation W122A leads to loss of this predicted interaction between the SMR domain and the mRNA (Fig. 4e, left). Conversely, if we apply a potential *favoring* the W122/F152 clamp interaction, the SMR domain more often moves into the active conformation (Fig. 4e, left). These observations are consistent with experimental results showing the W122A mutation leads to loss of Cue2 cleavage in the NGD^Slh1+^ mode [62]. We also tried the reverse experiment, applying a potential to pull the active site residues (D348, H350, R402) towards the mRNA, biasing the prediction to make that interaction more likely. Strikingly, this resulted in W122 and F152 more often clamping onto eS10 residues H85 and I86 (Fig. 4e, right). Again, the W122A mutation destabilizes this interaction.

The predicted structure of Cue2 on yeast disomes with Mbf1 is strikingly reminiscent of bacterial ribosome rescue factors whose SMR domains directly recognize the collision interface (Fig. 4f), and thus consistent with the known role of SMR domains as collision sensors [65,66]. In the cryo-EM structure of the *E. coli* endonuclease SmrB, for example, the SMR domain binds between the two small subunits, positioning its catalytic residues near the mRNA for cleavage (Fig. 4f). The SMR domain in SmrB binds on the opposite side of the mRNA than Cue2, however, because the N-terminal helix of SmrB, critical for ribosome binding, associates with uS2 (at the top of the *E. coli* disome shown in Fig. 4f). In contrast, the CUE domains of Cue2 are positioned next to uS10, eS10, and uS3 in the trailing ribosome (Fig. 4g), at the bottom of the yeast disome in Fig. 4f. In yeast, uS10 and uS3 are ubiquitylated by Hel2, as is eS10 in human cells, raising the possibility that the CUE domains of Cue2 help recruit it to this position, even though Ub moieties were not included in the scaffold in this prediction. Notably, the SMR domain of MutS2, a ribosome splitting factor in *B. subtilis*, binds in a very similar geometry as Cue2. MutS2 is recruited to *B. subtilis* ribosomes by the interaction of its KOW domain with uS10. These findings highlight the importance of SMR domains in sensing collisions and reveal how different additional attachment points, particularly r-proteins (e.g. uS10) in the head of the small subunit, may organize the binding geometry of these factors.

Using the same scaffold from the *S. cerevisiae* disome structure, but adding Ub chains to eS7, we predicted a structure that we propose represents the NGD^Slh1-^ mode. Here, with reasonable confidence (BCS = 0.58 and TM-R = 0.55), RiBoltz2 yields structures strikingly divergent from what we described above, with the changes arising from the CUE domains of Cue2 now binding ubiquitin (Fig. 4h). In this structure, the CUE domains steer Cue2 away from eS10 and the internal mRNA, instead facing outward, consistent with the reported data showing external cleavage of the mRNA upstream of the collided ribosomes [62,63]. In this structure, there is no interaction between Cue2 and Mbf1, in agreement with experimental data showing that Mbf1 is only necessary for the NGD^Slh1+^ mode.

In summary, our predictions suggest that Mbf1 and Cue2 form a complex at the disome interface in the Slh1+ mode of NGD. We also propose a structural basis for the role of the highly conserved W122, coordinating with F152 in a clamping interaction to bind r-protein eS10 selectively in the Slh1+ mode. We suggest that interactions between Cue2, Mbf1, and eS10 are crucial for orienting the SMR domain for endonuclease activity in the Slh1+ mode. The marked difference between the structures for NGD^Slh1+^ and NGD^Slh1−^ is driven by the ubiquitylation state of eS7, providing a potential structural explanation for the mutual exclusivity of the two modes of Cue2 activity. We speculate that Slh1 affects NGD outcomes indirectly; perhaps when Slh1 activity is lost, collisions are more long-lived, leading to higher levels of ubiquitylation of eS7 by Not4 and Hel2 [63], eventually leading Cue2 to cleave mRNAs outside of the collided ribosomes.

### LPXL motifs in Hel2 recognize the collided disome

Problems that arise during elongation lead to ribosome collisions that are sensed by the E3 ubiquitin ligase Hel2 in *S. cerevisiae* (ZNF598 in humans), triggering downstream ribosome rescue pathways [21,22,30,63,67]. Hel2 primarily polyubiquitylates r-proteins uS10 and uS3 in yeast, marking ribosomes for downstream steps, including subunit splitting by Slh1 and the RQT complex as well as mRNA cleavage by the endonuclease Cue2 [61,63,68–70]. Ubiquitylation by Hel2 is the rate-limiting step in these ribosome rescue pathways [30,71]. Although detailed studies have revealed many insights into Hel2 function [30,63,67–70], a structure of Hel2 bound to the collided disome has not yet been obtained, perhaps due to transient binding or multiple binding modes.

To predict the structure of Hel2 bound to collided yeast disomes, we chose an initial binding scaffold from the disome structure (PDB_ID: 6I7O, [63]) containing the anchor protein Asc1 (RACK1 in humans), where Hel2 is believed to bind [29,63,67,70]. RiBoltz2 predicts that Hel2 binds Asc1 at the disome interface (Fig. 5a) via several distinct binding modes that share conserved motifs and mechanisms. Due to the number of different binding modes and the intrinsically disordered nature of Hel2, the predicted structures have relatively low confidence (BCS = 0.39 and TM-R = 0.40). Thus, we scaled up the number of the predictions performed (n=20) and looked for contacts between Hel2 and Asc1 that were shared in these predicted structures. The sites in Asc1 that were more often predicted to bind Hel2 are highlighted in red in Fig. 5b.

**Figure 5.**
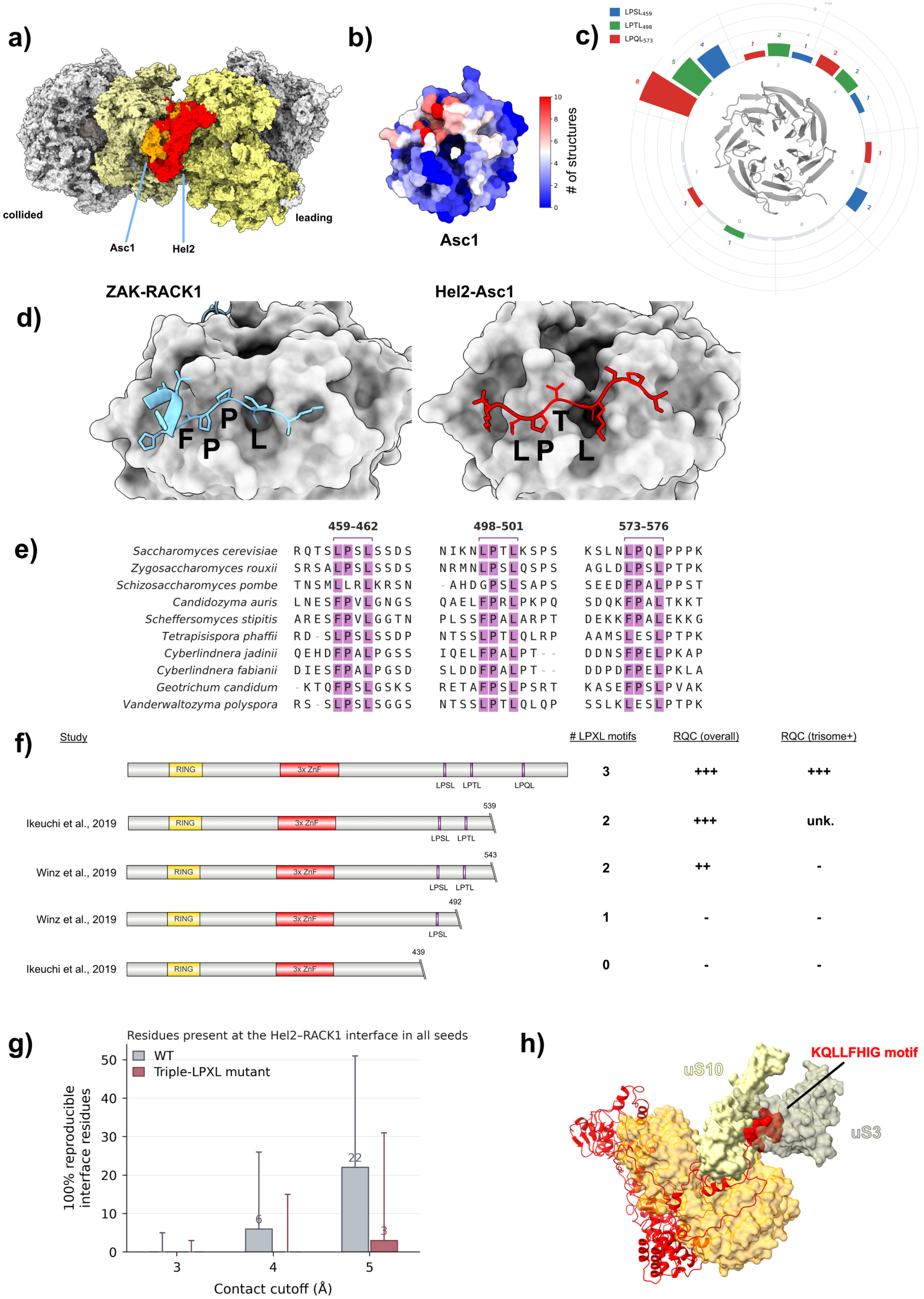
LPXL motifs drive Hel2 association with the collided disome. a) Predicted structure of Hel2 on the yeast disome (PDB_ID: 6I7O). b) Heatmap of Hel2 occupancy on Asc1 showing specific interactions maintained across 10 structures and c) LPXL motifs in Hel2 associate with a specific pocket on Asc1, shown in the same orientation. d) LPXL motifs are closely related to FPXL motifs found in other ribosome collision sensors like ZAK. Cryo-EM structure of ZAK on the human disome (left, PDB_ID: 9RPV, [29]) and predicted structure of Hel2 on Asc1 from yeast (right). e) Multiple Sequence Alignment showing the conservation of LPXL motifs in Hel2 in yeast. f) Previous domain deletion studies support an avidity-based model where LPXL motifs are important for Hel2 binding to ribosomes [63,67]. g) *in silico* mutagenesis of all three LPXL motifs to LPXG destroys prediction reproducibility. h) A conserved C-terminal domain motif forms a highly reproducible beta-sandwich interaction with uS10 and uS3.

A recent cryo-EM structure of the mammalian collision sensor ZAKα on collided human ribosomes defined the RACK1-interacting motif FPXL whose final leucine side chain inserts into a hydrophobic pocket between the blades of the WD40 repeats in RACK1 [29]. An FPXL motif in the dormancy factor SERBP1 also binds the same site in RACK1, acting as a negative regulator of ZAKα activation [29]. RiBoltz2 identifies three instances of a similar LPXL motif in Hel2 that most often bind to the same pocket in Asc1 as ZAKα binds in human RACK1 (Fig. 5c,d) [29]. In our predicted structure of Hel2 on collided yeast ribosomes, LPXL motifs (459-462, LPSL; 498-501, LPTL; 573-576, LPQL) are predicted to bind in this cleft in the two Asc1 proteins at the disome interface. Phylogenetic analysis of close relatives in yeast shows that the LPXL motifs are highly conserved, with some homologs showing the FPXL sequence found in human ZAKα (Fig. 5e). Moreover, there is even existing experimental evidence supporting our model: RNA crosslinking data corroborate localization of Hel2 residues 501 and 502 (near the second LPXL motif) to 18S rRNA near Asc1 [67].

We therefore propose an avidity-based model of Hel2 recruitment to collided ribosomes that rationalizes its affinity and specificity. Hel2 has the highest affinity for trisomes [69,70], where three copies of Asc1 provide binding sites for the three LPXL motifs. Two motifs recognize the juxtaposed Asc1 proteins at the first disome interface, and a third motif stretches to Asc1 on the third ribosome. In monosomes, only one LPXL motif is capable of binding, providing weak affinity; in disomes, motifs 1 and 2 bind at the Asc1 interface in the pockets defined by the disome interface geometry; and in trisomes, all motifs engage the three Asc1s. This model is supported by a series of deletion studies [63,67] wherein Hel2_1-543_ (missing LPXL motif 3) exhibits a loss in affinity specifically for trisomes and higher-order polysomes, with only minor loss in association with disomes (summarized in Fig. 5f). Hel2_1-492_, missing both motifs 2 and 3, shows overall loss in Hel2 binding, as does Hel2_1-439_ lacking all three motifs [63]. In agreement with these deletion studies, *in silico* mutagenesis of the final Leu in the three LPXL motifs lowers the number of contacts in the interface within a given radius in twenty predictions (Fig. 5g).

Although Hel2 primarily binds Asc1, several interactions were also observed with other parts of the ribosome, including rRNA. One interaction of particular interest involves the C-terminal motif KQLLFHIG, a conserved sequence seen in most predictions to engage uS10 and uS3 of the stalled ribosome via formation of a beta sandwich (Fig. 5h). This motif is ancient and conserved across fungal Hel2 homologs but curiously is lost in animals and replaced by a fourth FPXL motif (Fig. S3a,b). In conclusion, these results suggest how Hel2 might recognize a ribosome collision through multivalent interactions between motifs in Hel2 and their various binding sites on the ribosome.

### Discovery of novel ribosome-binding proteins in the E. coli y-ome

RiBoltz2 can also be used to identify new interactions between the ribosome and proteins not previously known to associate with the ribosome. Here, we screened 230 proteins of the uncharacterized proteome in *E. coli*, known as the “y-ome” [72,73], focusing exclusively on proteins annotated as cytosolic. Rather than screening these proteins against the entire ribosome surface (roughly thirty scaffolds), we demonstrate a proof-of-concept *in silico* screen against only a fraction of potential binding sites on the ribosome. Briefly, we took 215 proteins bound to ribosomes in structures in the PDB and the r-proteins they contact in the ribosome, creating lists of 572 positive pairs (which interact in the structures) and 2,588 negative pairs (that do not interact) (Fig. 6a). We then used the protein language model ESM2 to generate rich descriptions of each protein pair (known as embeddings) [2], which an ensemble classifier model then uses to rank potential ribosome binding sites for each y-ome protein. Starting from the highest ranked pairing, we carved a scaffold from the *E. coli* ribosome (PDB_ID 7K00 [74]) and predicted the structure of the given y-ome protein using RiBoltz2. These predictions were then scored by the classifier and regression models using the BCS and TM-R metrics.

**Figure 6.**
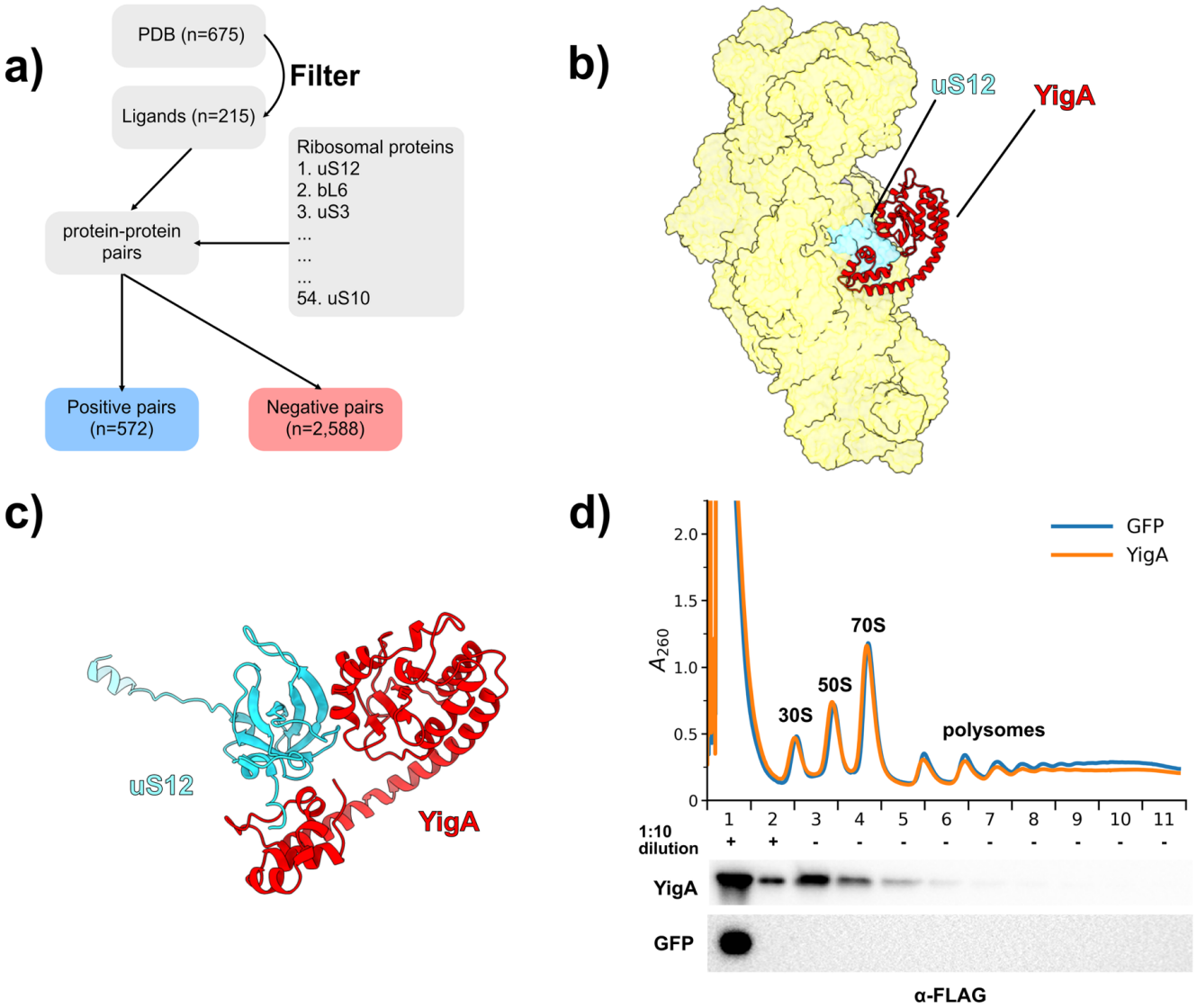
Screening of the soluble *E. coli* uncharacterized proteome for new ribosome-binding proteins. a) Construction of the training set for a model that ranks potential binding sites on the ribosome (based on r-proteins) using a protein language model, ESM2. b) Predicted structure of YigA bound to the 30S subunit, with uS12 highlighted in blue. c) Close-up view of YigA (red) and uS12 (blue). d) FLAG-YigA shows association with ribosomes across a sucrose gradient, as detected by Western Blot, whereas FLAG-GFP remains in the free fraction. Fractions 1 and 2 are loaded with 1:10 dilution.

Several hits in this screen with high confidence scores show significant corroborating evidence of ribosome binding and site-specific localization (Table 1). Two hits with putative roles in ribosome biogenesis stand out. First, YgiQ was previously hypothesized to be ribosome-associated as its expression in RNAseq datasets is strongly correlated with tRNA associated proteins, elongation and release factors, and r-proteins [72]. Recently, YgiQ, renamed to RlmX, was shown to methylate the 23S rRNA in the peptidyl-transferase center under conditions of hypoxia to enhance ribosome function [75]. A second protein, YbeZ, has been implicated in ribosome biogenesis due to its expression in the *ybe* operon and copurification with ribosome-binding protein YbeY [76,77], r-proteins, and other ribosome-associated factors [78]. Without human input, RiBoltz2 placed YbeZ on the 16S rRNA (Table 1), corroborating hypotheses that YbeZ is implicated in 16S rRNA maturation [79].

**Table 1.** Top 15 ranked predictions of the cytosolic y-ome bound to the ribosome, deduplicated by high score, after removing prophage or transposon elements. The full ranked cytosolic y-ome can be found in Supplementary Data.

| Rank | UniProt | Protein | BCS | TM-R | Ribosomal contacts | Experiment |
|---|---|---|---|---|---|---|
| 1 | P23305 | Uncharacterized protein YigA | 0.955 | 0.817 | A-site tRNA-Val; 16S rRNA; 30S ribosomal protein S12; 50S ribosomal protein L6; 23S rRNA | 5-azaC transcript-response hit; co-increased with r-proteins S6/S12/L11 [84] |
| 2 | P30852 | Protein Smf | 0.948 | 0.743 | A-site tRNA-Val; 23S rRNA; P-site tRNA-fMet; 50S ribosomal protein L16; 50S ribosomal protein L25 | – |
| 3 | P76505 | Uncharacterized protein YfdF | 0.943 | 0.790 | 16S rRNA; 30S ribosomal protein S12; A-site tRNA-Val; 23S rRNA; 50S ribosomal protein L14; mRNA | Yeast two-hybrid interaction with Era [81] |
| 4 | P37627 | Uncharacterized protein YhiJ | 0.939 | 0.755 | 23S rRNA; 50S ribosomal protein L6; A-site tRNA-Val; 16S rRNA; 50S ribosomal protein L14; 50S ribosomal protein L36; 50S ribosomal protein L19 | Co-transcribed with ribosome-bound ATPase RbbA [85] |
| 5 | P0ADN0 | Regulatory protein ViaA | 0.879 | 0.798 | 23S rRNA; A-site tRNA-Val; P-site tRNA-fMet; 50S ribosomal protein L16; 50S ribosomal protein L6 | – |
| 6 | P77381 | J domain containing protein DjlB | 0.873 | 0.745 | A-site tRNA-Val; 23S rRNA; 50S ribosomal protein L16; 50S ribosomal protein L25; 30S ribosomal protein S12; P-site tRNA-fMet | – |
| 7 | Q46861 | UPF0313 protein YgiQ | 0.852 | 0.725 | 16S rRNA; 30S ribosomal protein S12; 23S rRNA; A-site tRNA-Val; 30S ribosomal protein S17; 50S ribosomal protein L6 | 23S rRNA PTC methylation under hypoxia [75] |
| 8 | P28915 | Uncharacterized protein YbfC | 0.828 | 0.737 | 30S ribosomal protein S7; 30S ribosomal protein S21; 16S rRNA; 30S ribosomal protein S11; mRNA | – |
| 9 | P39902 | Protein SprT | 0.825 | 0.673 | 23S rRNA; A-site tRNA-Val; 50S ribosomal protein L16; 50S ribosomal protein L25; 5S rRNA | Positive genetic interaction with ribosomal protein RpmF/L32 [82] |
| 10 | P37348 | UPF0759 protein YecE | 0.823 | 0.605 | A-site tRNA-Val; 30S ribosomal protein S12; 23S rRNA; 16S rRNA; 50S ribosomal protein L6 | – |
| 11 | P77301 | Uncharacterized protein YbaP | 0.808 | 0.737 | 30S ribosomal protein S11; 16S rRNA; 30S ribosomal protein S21; 30S ribosomal protein S7 | – |
| 12 | P41039 | Uncharacterized protein YbiI | 0.803 | 0.641 | 23S rRNA; 16S rRNA; 30S ribosomal protein S12; A-site tRNA-Val | Affinity pull-down with RlhA [76] |
| 13 | P0A9K3 | PhoH-like protein YbeZ | 0.793 | 0.640 | 16S rRNA; 30S ribosomal protein S12; 30S ribosomal protein S20 | Affinity pull-down with ribosomal proteins S7/L6; bacterial two-hybrid with YbeY [78,86] |
| 14 | P36677 | Uncharacterized protein YhdN | 0.791 | 0.659 | 30S ribosomal protein S7; mRNA; 30S ribosomal protein S21; 16S rRNA; 30S ribosomal protein S11; P-site tRNA-fMet; 30S ribosomal protein S18 | – |
| 15 | P31443 | Uncharacterized protein YidF | 0.771 | 0.703 | 30S ribosomal protein S12; 16S rRNA; 23S rRNA; A-site tRNA-Val | – |

Several other hits have credible links to the ribosome that are not as well characterized. YfdF was found with high confidence in an experimental screen to bind the ribosome-associated GTPase Era, which binds the 30S subunit [80,81]. YggI, now known as SprT, has a strong genetic association with r-protein L32 [82]. YbiI was shown in another experimental screen to bind the ribosome-associated protein RlhA, which modifies 23S rRNA [76]. YhiJ is encoded near Yhil and the known ribosome-associated ATPase RbbA. Therefore, although its predictions are based solely on structure and sequence alignments, the RiBoltz2 screen revealed known and suspected ribosome-binding proteins in a screen against the y-ome.

Our top-scoring hit with the classifier is YigA (Table 1), an uncharacterized but highly conserved protein that has not previously been connected to ribosome biology. YigA is atypical in that it has an overall negative charge (pI = 6.06) and is not believed to bind RNA [83]. Indeed, in predicted poses, YigA binds the 30S subunit making contacts with uS12 (shown in blue in Fig. 6b) but few contacts with rRNA. A close-up view of the uS12 interaction with YigA is shown in Fig. 6c. To test whether it sediments with ribosomes, we expressed FLAG-tagged YigA and FLAG-tagged GFP (as a negative control) in *E. coli* and sedimented lysates through sucrose gradients. Unlike GFP, which is found exclusively in the top fractions of the gradient, YigA co-sediments with ribosomes. YigA probably associates modestly with ribosome subunits but is not highly enriched in 70S or polysome fractions (Fig. 6d). This observation is consistent with the expectation that the YigA binding site on uS12 in the 30S subunit is more accessible on free 30S than in the context of 70S ribosomes, where binding may be blocked by the large subunit or by tRNAs. This result demonstrates the potential utility of RiBoltz2 in the discovery of a novel ribosome-binding protein.

## Discussion

The prediction of structures of macromolecular complexes has been transformative for scientific discovery. RiBoltz2 enables application of this technology to the ribosome, as shown by its solid performance in predicting structures of proteins on ribosomes that in many cases closely resemble the known experimental structures. We develop two confidence metrics that are useful for thinking about novel predictions where experimental data are currently lacking. We hope that this work will serve as a starting point to develop more and more accurate models as algorithms improve and computational resources become more available.

We first used RiBoltz2 to provide predictions for several highly conserved ribosome-regulating proteins with no extant structure on the ribosome. These predictions agree with experimental data and lead to actionable hypotheses. We predict a structure of eIF2A in complex with the 40S and show occlusion of the mRNA channel and incompatibility with the initiation complex, suggesting a role similar to hibernation factors and sequestration of the 40S. We also predict interactions which clarify determinants of two modes of Cue2 activity [62] and propose a function for the residue W122 in a crucial interaction with eS10. We propose a structure-based model for Hel2 activity which agrees with experimental data [63,67] and parallels other ribosome collision sensors like ZAKα [29] and identify new interactions between Hel2 and r-proteins uS10 and uS3 and a C-terminal domain motif conserved across fungi. These results show the utility of RiBoltz2 in augmenting existing experimental data and proposing structural mechanisms for proteins with no known structure.

We also showcase RiBoltz2’s ability to perform *in silico* interaction screening, applying it to the soluble, uncharacterized *E. coli* proteome (the y-ome). The fact that 7 of the top 15 hits in the screen were previously implicated in protein synthesis suggests that RiBoltz2 is correctly identifying proteins that may bind ribosomes. We also show that the top hit in the screen, YigA, co-sediments with ribosome subunits on a sucrose gradient, consistent with the predicted binding site on 30S.

As an *in silico* tool, RiBoltz2 has several limitations. RiBoltz2 inherits limitations of its parent model, including poor performance on proteins which are challenging for Boltz-2 (e.g. orphan, viral, or de novo proteins). Moreover, modifying Boltz-2 to enforce the conformation of scaffolds carved from the ribosome structure introduces some limitations. First, RiBoltz2 may miss interactions between a protein and the ribosome if a conformational change in the surface of the ribosome is required for the interaction to occur. For interactions which require conformational changes on the ribosome, RiBoltz2 can be run in semifree mode, where portions of the ribosome scaffold are also allowed to diffuse freely.

Perhaps more troubling is the fact that enforcing scaffolds invalidates the usual confidence metrics such as ipTM. The BCS and TM-R metrics we derived show some utility but are not perfect. A high BCS or TM-R score is never definitive evidence for interaction, nor is a low score proof of non-interaction. Ultimately, the reliability of these metrics is limited by the relatively small number of structures of proteins bound to the ribosome in the databases, severely limiting our training data. To some extent, confidence in predictions increases when multiple predictions converge on a single structure. We also recommend running RiBoltz2 against multiple screening sites to help identify uniformly high scoring proteins that exhibit little specificity (e.g. general RNA binders). But we emphasize that experimental validation is always needed.

The RiBoltz2 architecture can be easily and seamlessly applied to all diffusion models and generalized to other megadalton scale complexes. In particular, the RiBoltz2 architecture is orthogonal to performance gains in efficiency. We anticipate that this method will continue to enable structural studies on the scale of AlphaFold for such complexes.

## Acknowledgments

The authors thank Becky Zordan for assistance with the YigA experiments and Marco Catipovic and Lindsey Soles for suggestions on the manuscript. This work was supported by National Institutes of Health grant R01GM136960 (to A.R.B.) and by the Howard Hughes Medical Institute (to R.G.).

## Author Contributions

J.R.O. conceived of the project and designed, implemented, and analyzed the outputs of the RiBoltz2 pipeline with feedback from A.R.B. J.R.O. selected the ribosome-binding proteins, proposed mechanistic models based on the predicted structures, and performed the YigA experiments with feedback from A.R.B. J.R.O. and A.R.B. wrote the manuscript. R.G. and A.R.B. provided supervision and funding.

## Materials & Correspondence

Requests for materials and other requests should be addressed to Allen Buskirk.

## Methods

The following services, programs, or packages were used: ColabFold [87], MMseqs2 [88], FreeSASA [89], the ref2015 Rosetta score function [90], Biopython [91], gemmi [92], PyRosetta [45], scikit-learn [93],

SciPy [94], cuEquivariance [95], Clustal Omega [96], UCSF ChimeraX [97], IBS 2.0 [98], and the RCSB PDB and UniProt databases [99,100]. Programming and code were assisted by Large Language Models.

## Pipeline overview

RiBoltz2 modifies the Boltz-2 diffusion-based structure prediction model [5]. RiBoltz2 makes inference on megadalton ribosomal complexes tractable on a single GPU with three design choices: (i) the experimental ribosomal context is “carved” to a local pocket around a user-defined anchor chain; (ii) carved-context atoms are “hard-clamped” to their experimental coordinates during diffusion sampling via a Procrustes-aligned override of the reverse-diffusion loop; and (iii) non-ribosomal binders diffuse freely under soft contact restraints, initialized near the clamped pocket. Conceptually, this is similar to the technique of truncating sequences under memory constraints, except that truncation is performed here in 3D in a context-aware fashion in a method made possible by various inference-time additions. Inference is performed with the boltz Python package (with boltz[cuda] extras) using cuequivariance kernels for SE(3)-equivariant operations. Multiple sequence alignments are generated by the ColabFold server (https://api.colabfold.com) with greedy pairing. All inference runs on a single NVIDIA A100 GPU and is implemented in Google Colab. Source code is available at https://github.com/jouyang4/riboltz2.

## Pocket carving and scaffold construction

For each experimental structure (mmCIF, downloaded from the RCSB), the target chain was identified by sequence alignment. Anchor chains were specified either by chain identifier or resolved automatically from a UniProt accession. A spatial pocket was defined as all residues within a cutoff radius (default 20 Å) of any heavy atom of the target or anchor chain. For memory limits, we used an adaptive carving heuristic was applied: starting from the beginning radius, if the prediction size exceeded a limit (default 18,000 atoms), the radius was decremented in 1 Å steps until the atom count was below the cap. Full implementation details are at https://github.com/jouyang4/riboltz2.

## Boltz-2 input specification

A Boltz-2 schema-v1 job YAML was constructed from each carved scaffold. Every non-target chain was added as a sequence entry of the appropriate molecular type (protein or RNA), with a template reference pointing to the carved CIF, the chain ID, force: true, and threshold: 1.0. The free binder was added as an additional sequence entry without any template. We avoided binding prediction to the interior of the ribosome with a soft pocket bias, applied via a pocket constraint (force: false, max_distance: 20.0 Å) listing the anchor contacts. Identical chains (e.g., paired r-proteins on a disome) were grouped into a single multi-ID sequence entry with shared template definitions. For interactions involving covalent modifications (e.g., K63-linked diubiquitin attached to eS7), an explicit bond constraint defined the isopeptide linkage and was supplemented with additional constraints (max_distance: 3.0 Å, force: true) supplying a diffusion-time steering potential to avoid artifacts with the custom diffusion. Example YAML inputs are at https://github.com/jouyang4/riboltz2.

## Hard-clamping of the diffusion trajectory

Boltz-2 templates bias but do not strictly enforce coordinates, resulting in sometimes catastrophic prediction failures. Particularly in cases of highly aphysical pocket fragments, such as the exit tunnel or disome interface, Boltz-2’s strong encoded physical priors override the template potential. To strictly enforce the experimental structure of ribosomal context, we patched boltz.model.modules.diffusionv2.sample() and boltz.model.models.boltz2.Boltz2 to accept clamp_coords and clamp_mask tensors (per-atom reference coordinates and a boolean mask) and applied five modifications to the reverse-diffusion loop:

1. **Initialization.** Clamped atoms were initialized at scaffold positions plus initialization-scale Gaussian noise.
2. **Skipped global alignment.** The default weighted_rigid_align step (SVD over the full atom mask) was disabled due to numerical instability.
3. **Procrustes override.** At the end of each denoising step, the predicted positions of clamped atoms were realigned to the scaffold reference by a Procrustes (SVD-based) rotation and translation. Clamped atoms were then overwritten with the Procrustes-aligned reference plus sigma-scaled Gaussian noise.
4. **Annealed soft repulsion.** Free atoms within 4 Å of any clamped atom were pushed away along the unit displacement vector to the K = 4 nearest clamped neighbours, with magnitude scaled by overlap depth, a repulsion strength of 5.0, and a linear noise-schedule anneal (1 − σ/σ_thresh, σ_thresh = 200). The total per-atom displacement was capped at 6 Å per step to prevent overshoot. This step is particularly critical in complexes with duplicate chain identities to prevent a known hallucination with the Boltz-2 model.
5. **Final-step batch resizing.** When FK steering resampled particles to one per ensemble at the final step, clamp tensors were sliced to match the shrunken batch dimension.

After diffusion completed, we overwrote clamped atoms with the scaffold coordinates and re-applied the same rigid transform to all free atoms to allow exact alignment to the original structure, and to ensure that all free-atom poses are reported in the experimental reference frame. The patched diffusion sampler is compatible with FK steering, physical-guidance updates, and contact-guidance updates. The full patch source and implementation code is at https://github.com/jouyang4/riboltz2.

## Inference settings

For the benchmark, Boltz-2 was run with recycling_steps=3, sampling_steps=300, one diffusion sample per seed, max_parallel_samples=1, fk_steering=False, and contact_guidance_update=True. For case-study predictions, sampling_steps=500, fk_steering=True, physical_guidance_update=True, and contact_guidance_update=True were used. Flash attention and memory-efficient SDP were enabled where available. Each prediction occupied approximately 25-75 GB of A100 VRAM and completed in under five minutes for monosome contexts and under twenty minutes for disome contexts. Default and per-scaffold configuration files and predicted structures are at https://github.com/jouyang4/riboltz2.

## Iterative refinement

For binders whose predicted footprint exceeded the initial pocket carve, an iterative cycle was used. After an initial carve and prediction, the predicted free-binder coordinates were used as new "target atoms" for a second carving pass at a smaller radius (15 Å), allowing contextual incorporation of any newly contacted ribosomal residues. The scaffold was rebuilt, the free binder retained, and a new prediction launched with the same hard-clamp pipeline. Up to three iterations were performed for binders that progressively grew the interface. The previous iteration’s Cα coordinates were optionally passed to the next iteration as initialization hints for the free-atom initializer (“Big-bang initialization”).

## Benchmark dataset

The RiBoltz2 benchmark was constructed from RCSB PDB structures matching the query "ribosome" with more than five protein polymer entities, which yielded 2,681 candidate structures. Non-ribosomal protein chains were distinguished from core r-proteins by UniProt classification, Gene Ontology GO:0003735, or through text analysis. From the 2,681 candidates, structures containing more than one non-ribosomal protein chain were removed to define a single-target prediction task per entry, yielding 675 prediction-eligible structures spanning 259 unique RAPs (246 unique UniProt accessions). The full benchmark and curation logic is at https://github.com/jouyang4/riboltz2.

## Benchmark scoring

Predictions were scored against their source experimental structures via the surrounding ribosome context, and the associated quality metrics were computed directly from the overlaid predicted binder chain and experimental binder structure. All scoring code is at https://github.com/jouyang4/riboltz2.

## Structural Classifier Training

To evaluate whether RiBoltz2 correctly places a protein on the ribosome, we trained two Random Forest models on the benchmark predictions. The first is a classifier distinguishing successful predictions (TM-score ≥ 0.4) from incorrect poses and negative controls. The second predicts the TM-score directly, providing a continuous measure of prediction quality. The dataset contained 1,207 structures, including 472 positives, 202 incorrectly positioned predictions (hard negatives), and 533 structures of known RAPs predicted against incorrect ribosomal scaffolds (easy negatives). We calculated 22 features for each interface (15 geometric descriptors and 7 Rosetta energy terms) treating all ribosomal chains as one receptor.

Binders were clustered using MMseqs2 at 40% sequence identity and 80% coverage. We grouped the structures by both sequence cluster and organism, giving 232 groups for five-fold cross-validation, so that homologous binders from the same organism would not appear across training and validation sets. The classifier achieved an AUROC of 0.927 and AUPRC of 0.885.

We trained the regressor on the same dataset, assigning the benchmark TM-score to each prediction and zero to the easy negatives, with five-fold cross-validation grouped by sequence cluster only (185 groups). Applying the TM-score threshold of 0.4 to these regression predictions also yielded an AUROC of 0.935.

## Sequence-Level PPI Screening

We also developed a model to rank potential ribosomal binding sites (defined by r-proteins) from the protein sequence of binders, reducing the number of sites that needed to be tested with RiBoltz2. The training data were derived from experimental ribosomal complexes. Non-target chains were mapped to UniProt using SIFTS [101] and mmCIF metadata, and we identified interacting pairs by requiring at least three residue contacts within 5 Å. We retained at most two structures for each UniProt target and five partners for each bait, ranked by their mean number of contacts. Following sequence, taxonomy, and embedding filtering, we obtained 572 positive and 2,588 negative pairs from 215 baits.

For each protein, we extracted the layer 33 representation from the 650M-parameter ESM-2 model and averaged across residues, producing a vector of 1,280 dimensions. We then compared each pair of embeddings using standard vector operations and segment-level cosine similarity, yielding 3,853 features per pair. We used three different models to predict interactions from these features: ExtraTrees, HistGradientBoosting, and a two-layer multilayer perceptron (MLP). The outputs of these models were combined with logistic regression. Positive pairs were upweighted fivefold during training. We clustered the bait, partner, and proteome sequences together at 40% identity. For each fold, training was restricted to pairs where both sequences belonged to training clusters. We scored the held-out proteins against the available training baits and used the mean of the three highest pairwise probabilities as the final score for each protein. Across pooled out-of-fold validation, the PPI model achieved AUROC = 0.903 and AUPRC = 0.723.

We applied the model to the *E. coli* K-12 MG1655 reference proteome (UniProt UP000000625). Our follow-up set consisted of 230 cytosolic proteins from the *E. coli* y-ome, selected using the EcoCyc uncharacterized-gene annotations from Moore et al. (2024). Proteins without cytosolic localization were excluded. The top candidates were modeled using RiBoltz2, and their predicted structures were scored by the Random Forest classifier and regressor.

The source code, complete feature definitions, model hyperparameters, and screening pipelines are available at https://github.com/jouyang4/riboltz2.

## Analysis (Structure)

For targeted structure refinement, we focused on scaling the number of RiBoltz2 structure replicates. For mostly structured proteins, we found that structures were highly reproducible. However, for proteins which were highly disordered or which were found to have multiple binding modes, we scaled the number significantly and analyzed conservation of specific residue:residue interactions between the ribosome and the target. For example, for Hel2 and Cue2, we identified relevant motifs via overlay of all replicates and analysis of conserved interactions. We conducted this analysis via visualization in ChimeraX.

## Ribosome binding assay Expression of tagged proteins

C-terminal or N-terminal 1xFLAG (single GS linker) tagged chloramphenicol resistance pTAC vectors were verified by whole plasmid sequencing and transformed into *E. coli* DH5α, chosen for the genomic *lacY* knockout which prevents all-or-nothing expression feedback loops during induction. All growth conditions were 37 °C, 225 rpm shaking. Cells were grown overnight in 5 mL LB with chloramphenicol and then used to inoculate 50 mL LB, grown until OD600=0.6, after which 0.1 mM IPTG was added to induce for 3 h.

## Polysome profiles

Cells were harvested by filtration and snap frozen. Frozen pellets were combined with 600 μL lysis buffer (20 mM HEPES pH 8, 10 mM MgOAc_2_, 100 mM KOAc, 0.4% Triton-X 100, 0.1% NP-40, add 0.5% v/v 1 M CaOAc_2_, 20 U Turbo DNase I, 0.333 mg/mL CAM), lysed by cryogenic mill, and lysate diluted with more lysis buffer to equivalent A260 across cultures. Equivalent amounts of A260 units (5 A.U. in ∼100 μL) were loaded onto 10-50% sucrose gradients (20 mM HEPES pH 8, 10 mM MgOAc_2_, 100 mM KOAc, 0.4% TritonX 100, 0.1% NP-40, add 0.5% v/v 1M CaOAc_2_, 10-50% sucrose, 20 mM DTT). Gradients were spun in ultracentrifuge (SW41 rotor) at 35,000 RPM for 2.5 h at 4 °C before fractionation and A260 trace measurement. Samples were concentrated by TCA precipitation.

## Western Blot

Fractions 1 and 2 were diluted 10-fold with lysis buffer. 5μL of each fraction was loaded onto TGX SDS-PAGE gels and run at 200V. Protein was transferred to nitrocellulose membrane with Turbo-Transfer, incubated with shaking in 5% milk-TBST for 1 h, and incubated with shaking with 1:5000 anti-FLAG HRP conjugated antibody (#90296S) in 5% milk-TBST for 1 h. 3 washes were done with TBST for 10 minutes before imaging with chemiluminescence reagent (20:80 femto:pico or 40:60 femto:pico) before imaging for up to 5 minutes.

## References

1. Jumper, J. et al. Highly accurate protein structure prediction with AlphaFold. Nature 596, 583–589 (2021).

2. Lin, Z. et al. Evolutionary-scale prediction of atomic-level protein structure with a language model. Science 379, 1123–1130 (2023).

3. Abramson, J. et al. Accurate structure prediction of biomolecular interactions with AlphaFold 3. Nature 630, 493–500 (2024).

4. Krishna, R. et al. Generalized biomolecular modeling and design with RoseTTAFold All-Atom. Science 384, eadl2528 (2024).

5. Passaro, S. et al. Boltz-2: Towards Accurate and Efficient Binding Affinity Prediction. Preprint at 10.1101/2025.06.14.659707 (2025).

6. Tunyasuvunakool, K. et al. Highly accurate protein structure prediction for the human proteome. Nature 596, 590–596 (2021).

7. Akdel, M. et al. A structural biology community assessment of AlphaFold2 applications. Nat. Struct. Mol. Biol. 29, 1056–1067 (2022).

8. Terwilliger, T. C. et al. AlphaFold predictions are valuable hypotheses and accelerate but do not replace experimental structure determination. Nat. Methods 21, 110–116 (2024).

9. Mosalaganti, S. et al. AI-based structure prediction empowers integrative structural analysis of human nuclear pores. Science 376, eabm9506 (2022).

10. Fontana, P. et al. Structure of cytoplasmic ring of nuclear pore complex by integrative cryo-EM and AlphaFold. Science 376, eabm9326 (2022).

11. McCoy, A. J., Sammito, M. D. & Read, R. J. Implications of AlphaFold 2 for crystallographic phasing by molecular replacement. Acta Crystallogr. Sect. Struct. Biol. 78, 1–13 (2022).

12. O’Reilly, F. J. et al. Protein complexes in cells by AI-assisted structural proteomics. Mol. Syst. Biol. 19, e11544 (2023).

13. Humphreys, I. R. et al. Computed structures of core eukaryotic protein complexes. Science 374, eabm4805 (2021).

14. Burke, D. F. et al. Towards a structurally resolved human protein interaction network. Nat. Struct. Mol. Biol. 30, 216–225 (2023).

15. Lim, Y. et al. In silico protein interaction screening uncovers DONSON’s role in replication initiation. Science 381, eadi3448 (2023).

16. Schmid, E. W. & Walter, J. C. Predictomes, a classifier-curated database of AlphaFold-modeled protein-protein interactions. Mol. Cell 85, 1216–1232.e5 (2025).

17. Khatter, H., Myasnikov, A. G., Natchiar, S. K. & Klaholz, B. P. Structure of the human 80S ribosome. Nature 520, 640–645 (2015).

18. Simsek, D. et al. The Mammalian Ribo-interactome Reveals Ribosome Functional Diversity and Heterogeneity. Cell 169, 1051–1065.e18 (2017).

19. Susanto, T. T. et al. RAPIDASH: Tag-free enrichment of ribosome-associated proteins reveals composition dynamics in embryonic tissue, cancer cells, and macrophages. Mol. Cell 84, 3545–3563.e25 (2024).

20. Gamerdinger, M. & Deuerling, E. Cotranslational sorting and processing of newly synthesized proteins in eukaryotes. Trends Biochem. Sci. 49, 105–118 (2024).

21. Brandman, O. & Hegde, R. S. Ribosome-associated protein quality control. Nat. Struct. Mol. Biol. 23, 7–15 (2016).

22. Juszkiewicz, S. et al. ZNF598 Is a Quality Control Sensor of Collided Ribosomes. Mol. Cell 72, 469–481.e7 (2018).

23. Wu, C. C.-C., Peterson, A., Zinshteyn, B., Regot, S. & Green, R. Ribosome Collisions Trigger General Stress Responses to Regulate Cell Fate. Cell 182, 404–416.e14 (2020).

24. Lin, D., et al. Fold-CP: A Context Parallelism Framework for Biomolecular Modeling. Preprint at 10.48550/arXiv.2603.14806 (2026).

25. Desta, I. T., Porter, K. A., Xia, B., Kozakov, D. & Vajda, S. Performance and Its Limits in Rigid Body Protein-Protein Docking. Structure 28, 1071–1081.e3 (2020).

26. Ruff, K. M. & Pappu, R. V. AlphaFold and Implications for Intrinsically Disordered Proteins. J. Mol. Biol. 433, 167208 (2021).

27. Nwanochie, E. & Uversky, V. N. Structure Determination by Single-Particle Cryo-Electron Microscopy: Only the Sky (and Intrinsic Disorder) is the Limit. Int. J. Mol. Sci. 20, 4186 (2019).

28. Vind, A. C. et al. ZAKα Recognizes Stalled Ribosomes through Partially Redundant Sensor Domains. Mol. Cell 78, 700–713.e7 (2020).

29. Huso, V. L. et al. ZAK activation at the collided ribosome. Nature 649, 1051–1060 (2026).

30. De La Cruz, A. C. et al. Single-protein/RNA imaging reveals ZNF598 as a limiting factor in resolving collided ribosomes. EMBO J. 44, 5215–5232 (2025).

31. Li, W., Chang, S. T.-L., Ward, Fred. R. & Cate, J. H. D. Selective inhibition of human translation termination by a drug-like compound. Nat. Commun. 11, 4941 (2020).

32. Gutierrez, E. et al. eIF5A promotes translation of polyproline motifs. Mol. Cell 51, 35–45 (2013).

33. Schuller, A. P., Wu, C. C.-C., Dever, T. E., Buskirk, A. R. & Green, R. eIF5A Functions Globally in Translation Elongation and Termination. Mol. Cell 66, 194–205.e5 (2017).

34. Rauscher, R. et al. Evolving precision: rRNA expansion segment 7S modulates translation velocity and accuracy in eukaryal ribosomes. Nucleic Acids Res. 52, 4021–4036 (2024).

35. Best, K. et al. Structural basis for clearing of ribosome collisions by the RQT complex. Nat. Commun. 14, 921 (2023).

36. Parker, M. D. & Karbstein, K. Quality control ensures fidelity in ribosome assembly and cellular health. J. Cell Biol. 222, e202209115 (2023).

37. Cheng, J. et al. The nucleoplasmic phase of pre-40S formation prior to nuclear export. Nucleic Acids Res. 50, 11924–11937 (2022).

38. Greber, B. J. et al. Insertion of the Biogenesis Factor Rei1 Probes the Ribosomal Tunnel during 60S Maturation. Cell 164, 91–102 (2016).

39. Bradatsch, B. et al. Arx1 functions as an unorthodox nuclear export receptor for the 60S preribosomal subunit. Mol. Cell 27, 767–779 (2007).

40. Kraushar, M. L. et al. Protein Synthesis in the Developing Neocortex at Near-Atomic Resolution Reveals Ebp1-Mediated Neuronal Proteostasis at the 60S Tunnel Exit. Mol. Cell 81, 304–322.e16 (2021).

41. Zhang, Y. & Skolnick, J. Scoring function for automated assessment of protein structure template quality. Proteins Struct. Funct. Bioinforma. 57, 702–710 (2004).

42. Xu, J. & Zhang, Y. How significant is a protein structure similarity with TM-score = 0.5? Bioinformatics 26, 889–895 (2010).

43. Basu, S. & Wallner, B. DockQ: A Quality Measure for Protein-Protein Docking Models. PLOS ONE 11, e0161879 (2016).

44. Mirabello, C. & Wallner, B. DockQ v2: improved automatic quality measure for protein multimers, nucleic acids, and small molecules. Bioinformatics 40, btae586 (2024).

45. Chaudhury, S., Lyskov, S. & Gray, J. J. PyRosetta: a script-based interface for implementing molecular modeling algorithms using Rosetta. Bioinformatics 26, 689–691 (2010).

46. Merrick, W. C. & Anderson, W. F. Purification and characterization of homogeneous protein synthesis initiation factor M1 from rabbit reticulocytes. J. Biol. Chem. 250, 1197–1206 (1975).

47. Adams, S. L., Safer, B., Anderson, W. F. & Merrick, W. C. Eukaryotic initiation complex formation. Evidence for two distinct pathways. J. Biol. Chem. 250, 9083–9089 (1975).

48. Filipowicz, W. et al. Polypeptide chain initiation in eukaryotes: initiation factor requirements for translation of natural messengers. Proc. Natl. Acad. Sci. 73, 44–48 (1976).

49. Komar, A. A. et al. Novel Characteristics of the Biological Properties of the Yeast *Saccharomyces cerevisiae* Eukaryotic Initiation Factor 2A. J. Biol. Chem. 280, 15601–15611 (2005).

50. Kim, E. et al. eIF2A, an initiator tRNA carrier refractory to eIF2α kinases, functions synergistically with eIF5B. Cell. Mol. Life Sci. 75, 4287–4300 (2018).

51. Anderson, R. et al. eIF2A-knockout mice reveal decreased life span and metabolic syndrome. FASEB J. 35, e21990 (2021).

52. Golovko, A. et al. The eIF2A knockout mouse. Cell Cycle 15, 3115–3120 (2016).

53. Roiuk, M., Neff, M. & Teleman, A. A. Human eIF2A has a minimal role in translation initiation and in uORF-mediated translational control in HeLa cells. eLife 14, RP105311 (2025).

54. Zoll, W. L., Horton, L. E., Komar, A. A., Hensold, J. O. & Merrick, W. C. Characterization of Mammalian eIF2A and Identification of the Yeast Homolog. J. Biol. Chem. 277, 37079–37087 (2002).

55. Gaikwad, S., Ghobakhlou, F., Zhang, H. & Hinnebusch, A. G. Yeast eIF2A has a minimal role in translation initiation and uORF-mediated translational control in vivo. eLife 12, RP92916 (2024).

56. Grove, D. J., Levine, D. J. & Kearse, M. G. Increased levels of eIF2A inhibit translation by sequestering 40S ribosomal subunits. Nucleic Acids Res. 51, 9983–10000 (2023).

57. Yigit, M. et al. The alternative initiation factor eIF2A regulates 40S subunit turnover in ribosome-associated quality control. Preprint at 10.1101/2025.05.22.655611 (2025).

58. Pellegrino, S., Dent, K. C., Spikes, T. & Warren, A. J. Cryo-EM reconstruction of the human 40S ribosomal subunit at 2.15 Å resolution. Nucleic Acids Res. 51, 4043–4054 (2023).

59. Wei, L.-H., Sun, Y. & Guo, J. U. Genome-wide CRISPR screens identify noncanonical translation factor eIF2A as an enhancer of SARS-CoV-2 programmed −1 ribosomal frameshifting. Cell Rep. 42, 112987 (2023).

60. Polikanov, Y. S., Blaha, G. M. & Steitz, T. A. How Hibernation Factors RMF, HPF, and YfiA Turn Off Protein Synthesis. Science 336, 915–918 (2012).

61. D’Orazio, K. N. et al. The endonuclease Cue2 cleaves mRNAs at stalled ribosomes during No Go Decay. eLife 8, e49117 (2019).

62. Tomomatsu, S. et al. Two modes of Cue2-mediated mRNA cleavage with distinct substrate recognition initiate no-go decay. Nucleic Acids Res. 51, 253–270 (2023).

63. Ikeuchi, K. et al. Collided ribosomes form a unique structural interface to induce Hel2-driven quality control pathways. EMBO J. 38, e100276 (2019).

64. Pochopien, A. A. et al. Structure of Gcn1 bound to stalled and colliding 80S ribosomes. Proc. Natl. Acad. Sci. 118, e2022756118 (2021).

65. Saito, K. et al. Ribosome collisions induce mRNA cleavage and ribosome rescue in bacteria. Nature 603, 503–508 (2022).

66. Park, E. N. et al. B. subtilis MutS2 splits stalled ribosomes into subunits without mRNA cleavage. EMBO J. 43, 484–506 (2024).

67. Winz, M.-L., Peil, L., Turowski, T. W., Rappsilber, J. & Tollervey, D. Molecular interactions between Hel2 and RNA supporting ribosome-associated quality control. Nat. Commun. 10, 563 (2019).

68. Matsuo, Y. et al. Ubiquitination of stalled ribosome triggers ribosome-associated quality control. Nat. Commun. 8, 159 (2017).

69. Matsuo, Y. et al. RQT complex dissociates ribosomes collided on endogenous RQC substrate SDD1. Nat. Struct. Mol. Biol. 27, 323–332 (2020).

70. Scazzari, M., Zhang, Y., Moddemann, A. & Rospert, S. Stalled disomes marked by Hel2-dependent ubiquitin chains undergo Ubp2/Ubp3-mediated deubiquitination upon translational run-off. *Commun*. Biol. 8, 132 (2025).

71. Goldman, D. H., Livingston, N. M., Movsik, J., Wu, B. & Green, R. Live-cell imaging reveals kinetic determinants of quality control triggered by ribosome stalling. Mol. Cell 81, 1830–1840.e8 (2021).

72. Ghatak, S., King, Z. A., Sastry, A. & Palsson, B. O. The y-ome defines the 35% of *Escherichia coli* genes that lack experimental evidence of function. Nucleic Acids Res. 47, 2446–2454 (2019).

73. Moore, L. R. et al. Revisiting the y-ome of *Escherichia coli*. Nucleic Acids Res. 52, 12201–12207 (2024).

74. Watson, Z. L. et al. Structure of the bacterial ribosome at 2 Å resolution. eLife 9, e60482 (2020).

75. Ishiguro, K. et al. Hypoxia-induced ribosomal RNA modifications in the peptidyl-transferase center contribute to anaerobic growth of bacteria. Mol. Cell 86, 78–96.e10 (2026).

76. Arifuzzaman, M. et al. Large-scale identification of protein–protein interaction of *Escherichia coli* K-12. Genome Res. 16, 686–691 (2006).

77. Hu, P. et al. Global Functional Atlas of *Escherichia coli* Encompassing Previously Uncharacterized Proteins. PLoS Biol. 7, e1000096 (2009).

78. Butland, G. et al. Interaction network containing conserved and essential protein complexes in *Escherichia coli*. Nature 433, 531–537 (2005).

79. Andrews, E. S. V. & Patrick, W. M. The hypothesized role of YbeZ in 16S rRNA maturation. Arch. Microbiol. 204, 114 (2022).

80. Sayed, A., Matsuyama, S. & Inouye, M. Era, an Essential *Escherichia coli* Small G-Protein, Binds to the 30S Ribosomal Subunit. Biochem. Biophys. Res. Commun. **264**, 51–54 (1999).

81. Rajagopala, S. V. et al. The binary protein-protein interaction landscape of *Escherichia coli*. Nat. Biotechnol. 32, 285–290 (2014).

82. Gagarinova, A. et al. Systematic Genetic Screens Reveal the Dynamic Global Functional Organization of the Bacterial Translation Machinery. Cell Rep. 17, 904–916 (2016).

83. Bressin, A. et al. TriPepSVM: de novo prediction of RNA-binding proteins based on short amino acid motifs. Nucleic Acids Res. 47, 4406–4417 (2019).

84. Militello, K. T. et al. 5-azacytidine induces transcriptome changes in Escherichia coli via DNA methylation-dependent and DNA methylation-independent mechanisms. BMC Microbiol. 16, 130 (2016).

85. Kiel, M. C., Aoki, H. & Ganoza, M. C. Identification of a ribosomal ATPase in Escherichia coli cells. Biochimie 81, 1097–1108 (1999).

86. Vercruysse, M. et al. Identification of YbeY-Protein Interactions Involved in 16S rRNA Maturation and Stress Regulation in Escherichia coli. mBio 7, e01785–16 (2016).

87. Mirdita, M. et al. ColabFold: making protein folding accessible to all. Nat. Methods 19, 679–682 (2022).

88. Steinegger, M. & Söding, J. MMseqs2 enables sensitive protein sequence searching for the analysis of massive data sets. Nat. Biotechnol. 35, 1026–1028 (2017).

89. Mitternacht, S. FreeSASA: An open source C library for solvent accessible surface area calculations. F1000Research **5**, 189 (2016).

90. Alford, R. F. et al. The Rosetta All-Atom Energy Function for Macromolecular Modeling and Design. J. Chem. Theory Comput. 13, 3031–3048 (2017).

91. Cock, P. J. A. et al. Biopython: freely available Python tools for computational molecular biology and bioinformatics. Bioinformatics 25, 1422–1423 (2009).

92. Wojdyr, M. GEMMI: A library for structural biology. J. Open Source Softw. 7, 4200 (2022).

93. Pedregosa, F. et al. Scikit-learn: Machine Learning in Python. J. Mach. Learn. Res. 12, 2825–2830 (2011).

94. Virtanen, P. et al. SciPy 1.0: fundamental algorithms for scientific computing in Python. Nat. Methods 17, 261–272 (2020).

95. NVIDIA. cuEquivariance. (2024).

96. Sievers, F. et al. Fast, scalable generation of high-quality protein multiple sequence alignments using Clustal Omega. Mol. Syst. Biol. 7, 539 (2011).

97. Pettersen, E. F. et al. UCSF ChimeraX: Structure visualization for researchers, educators, and developers. Protein Sci. 30, 70–82 (2021).

98. Xie, Y. et al. IBS 2.0: an upgraded illustrator for the visualization of biological sequences. Nucleic Acids Res. 50, W420–W426 (2022).

99. The UniProt Consortium. UniProt: the Universal Protein Knowledgebase in 2023. Nucleic Acids Res. 51, D523–D531 (2023).

100. Berman, H. M. et al. The Protein Data Bank. Nucleic Acids Res. 28, 235–242 (2000).

101. Dana, J. M. et al. SIFTS: updated Structure Integration with Function, Taxonomy and Sequences resource allows 40-fold increase in coverage of structure-based annotations for proteins. Nucleic Acids Res. **47**, D482–D489 (2019).

