## Supplemental FIgures for "Predicting the structure of proteins on the ribosome with RiBoltz2"

### Figure S1

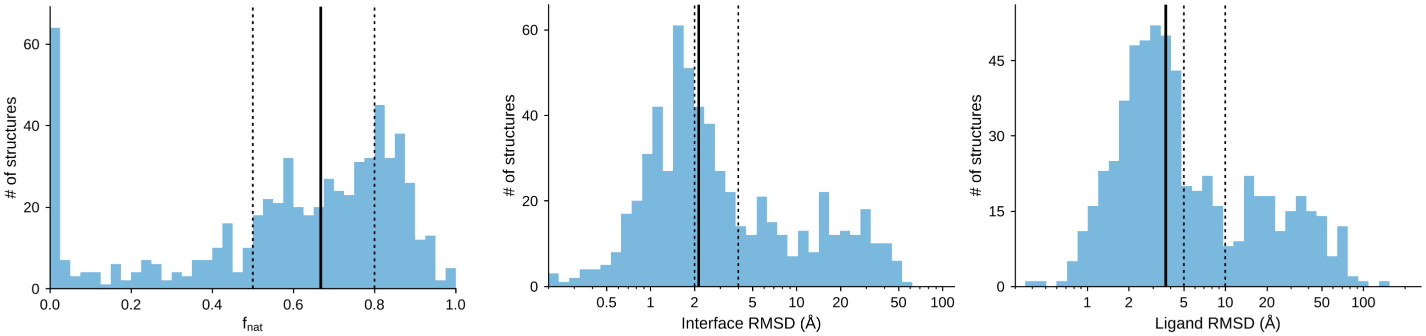


Distributions of fnat (fraction of natural contacts, left), iRMSD (interface RMSD, center) and ligand RMSD (right) for the benchmark.

### Figure S2

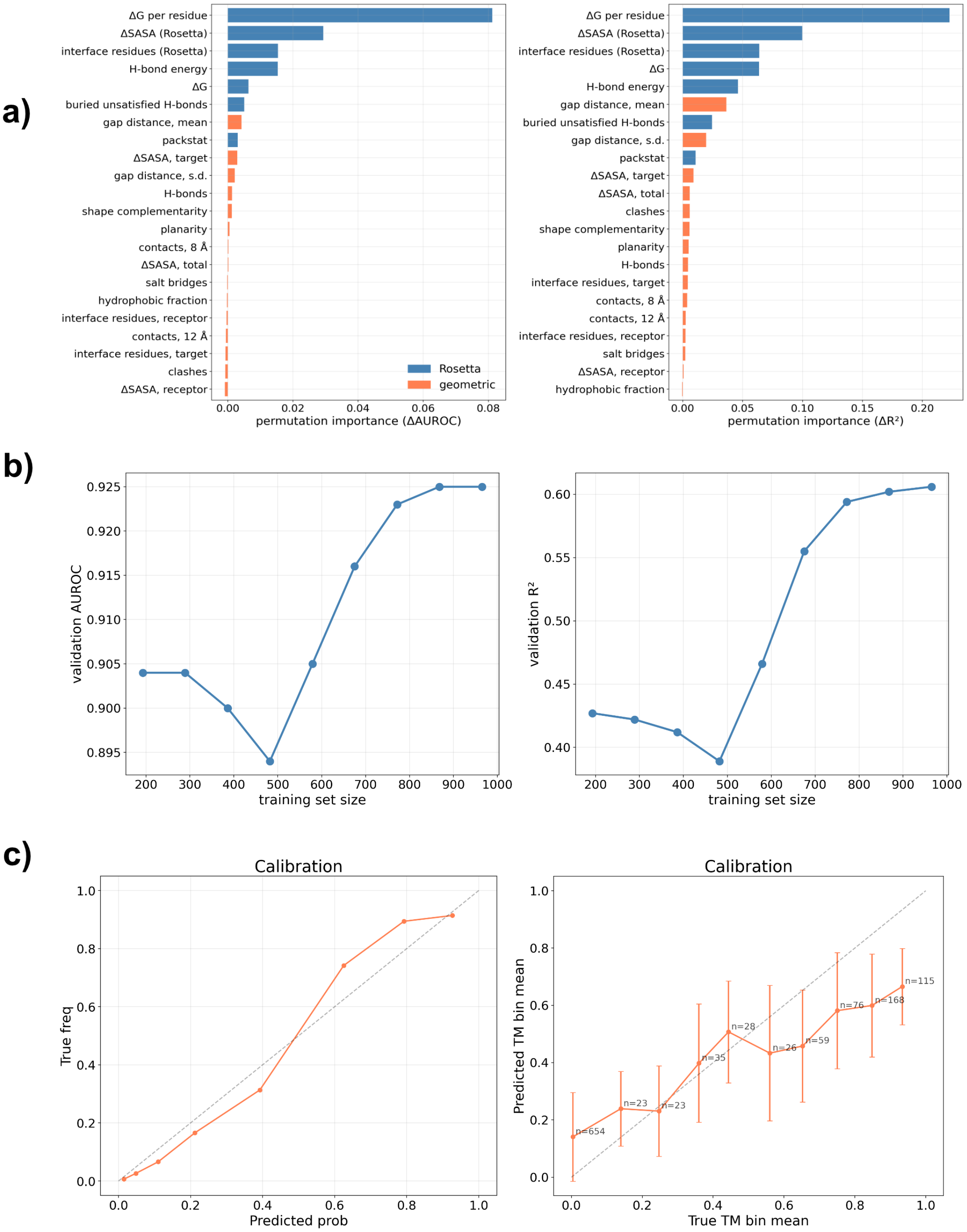



a) PyRosetta biophysical feature importance for the classifier model (left) and regressor model (right).

b) Learning curves for classifier model (left) and regressor model (right) showing plateau after around 900 total structures.

c) Calibration of classifier model as a probability of binding (left) and of the regressor model's distribution of TM-scores (right)

### Figure S3

**a)**

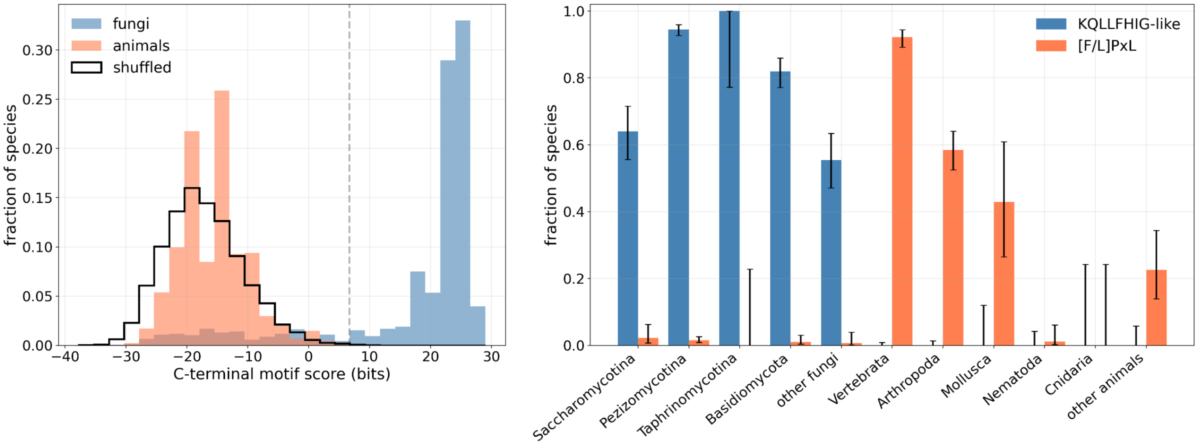


**b)**

| **Fungi** | | **KQLLFHIG-like** | |
|---|---|---|---|
| **Saccharomycotina** | | | |
| *Saccharomyces cerevisiae* | TTSGGNKKKGKQ | KQLLFHIG | V---- |
| *Kluyveromyces lactis* | LPASGSKKKSKQ | KQLLFHIG | I---- |
| *Zygosaccharomyces rouxii* | QSSSSNKKKDKR | KQLLFHIG | I---- |
| *Henningerozyma blattae* | SISSTGKKGKKQ | KQLLFHIG | V---- |
| *Nakaseomyces bracarensis* | SLNSKSKKKGKQ | KQLLFHIG | V---- |
| *Eremothecium gossypii* | PTSGKSKGKQKQ | KQLLFHVG | L---- |
| *Monosporozyma servazzii* | TNGKGKKGKGKQ | KQLLYHIG | V---- |
| *Yarrowia lipolytica* | ENPNTLKTTKKG | KKIVLDLG | L---- |
| *Candida albicans* | DKRKQKMKRKQE | KLLFSNAI | ----- |
| *Candidozyma duobushaemuli* | PIIDKKAEKLRR | KQERAQRK | ----- |
| **Pezizomycotina** | | | |
| *Decorospora gaudefroyi* | GAAGKKKGNKGK | KQTLFQWG | ----- |
| *Alternaria dauci* | SAAGKKKGNKGK | KQTLFQWG | ----- |
| *Zymoseptoria tritici* | EGAGKKKGNKGK | KQMLFQWG | ----- |
| *Aspergillus fumigatus* | SAGGKKGKGKKG | KQTLFHFG | ----- |
| *Aspergillus nidulans* | AAEGKKGKGKKG | KQTLFHFG | ----- |
| *Aspergillus cristatus* | GGGGKKGKGKKG | KQTLFHFG | ----- |
| *Pyricularia oryzae* | SGQGGKKKKQGK | KQVLVQWG | ----- |
| *Neurospora crassa* | GAGGGKGKKKQK | KQVLVQWG | ----- |
| *Neoarthrinium moseri* | GGKGKKKGKQGR | KQVLVQWG | ----- |
| *Gibberella zeae* | EAGGKKKGGKKG | KKVLVQWG | ----- |
| **Taphrinomycotina** | | | |
| *Protomyces lactucae-debilis* | TVQGKGKKKQKQ | KQLLFNYG | LQRG- |
| *Saitoella complicata* | HDQSGGKKKKKQ | KQVLFRHG | L---- |
| *Schizosaccharomyces pombe* | TMGVSKKKNGKK | QTVLFHIG | ----- |
| *Schizosaccharomyces cryophilus* | RPTASKRKNGKK | QTVLFHLG | ----- |
| *Schizosaccharomyces osmophilus* | RPSASKKKNGKK | QTVLFHLG | ----- |
| *Schizosaccharomyces octosporus* | RNSASKKKNGKK | QTVLFHLG | ----- |
| *Schizosaccharomyces japonicus* | SSAKVVKKNKKK | QTVLFHLG | ----- |
| *Taphrina deformans* | PVAATKGKKKPK | KQLLFSQG | LQRG- |
| *Pneumocystis wakefieldiae* | ELKMKGGKKNKK | GTVIFHVG | ----- |
| *Pneumocystis jirovecii* | KTELKNRKKNKK | GTIIFRMG | ----- |
| **Basidiomycota** | | | |
| *Psilocybe cyanescens* | AGGKGKKSKGKQ | KQTLFTLG | SFPT- |
| *Collybia nuda* | NGGKGKKGKGKQ | KQTLFTLG | SFPA- |
| *Fistulina hepatica* | TNGKGKKGKGKQ | KQTLFTLG | AFPA- |
| *Coprinopsis cinerea* | GGGGKGKKKGKQ | KQMLFTLG | SYPT- |
| *Rhizoctonia solani* | TNTGGKGKKKKG | KETLFTLG | SFPN- |
| *Apiotrichum porosum* | EPKPASKKKGKQ | KQLLFTVS | ARPS- |
| *Cryptococcus neoformans* | QQQGAGKKKGKQ | KQLLFSVS | ARP-- |
| *Kwoniella shandongensis* | GQSGGGKKKGKG | KQLLFSVS | ARP-- |
| *Puccinia graminis* | STHAGGGNKKSK | KIVLFTNS | RA--- |
| *Mycosarcoma maydis* | TKARRNKGVQMM | TLGGVHRG | ----- |
| **Other fungi** | | | |
| *Rhizopus stolonifer* | ESNTKKKKGKKG | KQVLFRVG | L---- |
| *Umbelopsis ramanniana* | PLPNGKKSKKKG | KQVLFRVG | L---- |
| *Actinomortierella ambigua* | LETTGGKKKKNK | KKILFHVG | ----- |
| *Rhizophagus irregularis* | GNKKKKQKKQKG | KNVIFHLG | PKNYQ |
| *Choanephora cucurbitarum* | DTQDNKKKKGRK | NKVLFRVG | L---- |
| *Mucor circinelloides* | ASSNGKKKKGRK | NNVLFRVG | L---- |
| *Parasitella parasitica* | ASSNNKKKKGRK | NNVLFRVG | L---- |
| *Paraglomus brasilianum* | EPAESSSKKKPN | KKVILRIG | ----- |
| *Synchytrium microbalum* | PESQKKKKKGRQ | KDILLQFG | ----- |
| *Smittium megazygosporum* | SQDSRDGSKKTQ | KNVVLRIL | ----- |

| **Animals** | | **[F/L]PxL** | |
|---|---|---|---|
| **Vertebrata** | | | |
| *Anas zonorhyncha* | VTHKALHIEDEE | FPSL | QAISRIIS------------- |
| *Aythya fuligula* | VTHKALHIEDEE | FPSL | QAISRIIS------------- |
| *Danio rerio* | NTHKTLHIGDDD | FPSL | QAISKIIS------------- |
| *Gallus gallus* | VTHKALHIEDEE | FPSL | QAISRIIS------------- |
| *Homo sapiens* | SHQALHAARDDD | FPSL | QAIARIIT------------- |
| *Leptonychotes weddellii* | GHQALHAAQDND | FPSL | QAIARILT------------- |
| *Mus musculus* | SHQALHAARDDD | FPSL | QAIARIIT------------- |
| *Podarcis lilfordi* | SHKALHMEEEEE | FPSL | QAISRIIS------------- |
| *Tetraodon nigroviridis* | SHKSLHNRDGEE | FPSL | QSISRICS------------- |
| *Xenopus tropicalis* | ASHKKLHLEDHD | FPSL | QATRRIIS------------- |
| **Arthropoda** | | | |
| *Polyplax serrata* | KQHLLNHSLEQN | FPSL | KVNSWTK-------------- |
| *Drosophila melanogaster* | KSHQQAHELTKN | FPVL | GSSASNTHRN----------- |
| *Drosophila rhopaloa* | QDHQKAHDLIKN | FPVL | GSSASNTHRN----------- |
| *Apis mellifera* | RTHMTNHTLESH | FPAL | GKNNGLSQKYS---------- |
| *Daphnia pulex* | KHHLANHSLETH | FPSL | GTAQDDITWNKR--------- |
| *Tribolium castaneum* | SEHYNYHALDSQ | FPSL | GKTPEGGNAWRK--------- |
| *Chironomus riparius* | SLHVQSHSLENS | FPTL | SKKISSSKAAGGKK------- |
| *Anopheles gambiae* | TEHYQTHYMENN | FPKL | GKVDDGKVGSSAWKK------ |
| *Vespula maculifrons* | QTHMVNHTLENH | FPVL | GKNNTGPNKNMWVRK------ |
| *Bactrocera dorsalis* | QNHRKQHELKEN | FPML | GDGNSGSNMTKTATPANTRK- |
| **Mollusca** | | | |
| *Biomphalaria glabrata* | LEHHRQHNNFSD | FPTL | GASMSNLNKVLCK-------- |
| *Biomphalaria pfeifferi* | LEHHRQHNNFSD | FPTL | GASMSNLNKVLCK-------- |
| *Mytilus galloprovincialis* | TEHTSIHGSASD | FPSL | GDGGGGHCLRSWVKGK----- |
| *Solemya velum* | DNHMECHFQEAE | FPSL | NSCWSQNLKCNAWIKAT---- |
| *Mizuhopecten yessoensis* | NQHIAMHDTGSD | FPSL | HSDSSSRPVGLKEWVKAQ--- |
| *Tegillarca granosa* | KHISVHGKVDMD | FPSL | HSDTVPSGSVLKAWVKAN--- |
| *Dreissena polymorpha* | HPHVSTHHLQDD | FPSL | VSDRASAVNVRPATWVRSK-- |
| *Mactra antiquata* | NHHLSMHEINTD | FPSL | SNNTKVPSSKFPSGSWVKA-- |
| *Sinanodonta woodiana* | NSHVKQHNLDTD | FPSL | YGDSEPVSQRLGLGAWVKAK- |
| *Mya arenaria* | NKHLAGHSIQSD | FPAL | STEPGSGNRGMPSGRWMKANH |
| **Nematoda** | | | |
| *Nippostrongylus brasiliensis* | NVAPAYTPQTED | FPTL | NNSRPDPSLNVSSA------- |
| **Other animals** | | | |
| *Owenia fusiformis* | TLHISIHNLQSD | FPVL | --------------------- |
| *Priapulus caudatus* | TMHQSSHSLDAD | FPAL | SVR------------------ |
| *Bugula neritina* | YHEAQHGVGAED | FPLL | SSSRTTGARKAW--------- |
| *Lingula anatina* | EMHLAAHGLHTD | FPSL | GGIAASLSSAKK--------- |
| *Branchiostoma floridae* | SSVLPPPGLIQD | FPSL | GEPFGAKKTSAWKKM------ |
| *Branchiostoma lanceolatum* | SSVLPPPGLIQD | FPSL | GEPFGTKKTSAWKKM------ |
| *Adineta ricciae* | EHNSSHLEFNIQ | FPSL | PAAALPLGRGSGKKKK----- |
| *Adineta steineri* | EHNSNHPEFNTQ | FPSL | PAAALPIGRATGKKKK----- |
| *Rotaria socialis* | EHNSNHTEFNTQ | FPSL | PAAAVQLGRGRGKKNK----- |
| *Saccoglossus kowalevskii* | NSHVASHDLDSD | FPAL | SSTTVSMPPSTAGAWVKGK-- |

a) Conservation of the yeast Hel2 CTD motif in fungi v.s. animals (left) showing strong conservation in fungi and total loss in animals. The CTD motif is replaced by a fourth FPXL motif conserved in animals (right)

b) Multiple Sequence Alignment of a set of representative animal and fungi species from several phyla in each kingdom. The yeast-like Hel2 CTD motif is highly conserved in yeast, whereas the fourth FPXL is highly conserved in animals.
